# Unifying molecular spectrum simulation and structure elucidation in a predictive latent space

**DOI:** 10.64898/2026.12.09.772517

**Authors:** Jianbo Qiao, Shaoye Zhang, Junru Jin, Ding Wang, Quan Zou, Ran Su, Leyi Wei

**Affiliations:** School of Computer Software, Tianjin University, Tianjin 300350, China; School of Software, Shandong University, Jinan 250101, China; New Laboratory of Pattern Recognition (NLPR), State Key Laboratory of Multimodal Artificial Intelligence Systems (MAIS), Institute of Automation, Chinese Academy of Sciences, Beijing 100190, China; School of Artificial Intelligence, University of Chinese Academy of Sciences, Beijing 100049, China; Institute of Fundamental and Frontier Sciences, University of Electronic Science and Technology of China, Chengdu 610054, China; Faculty of Applied Sciences, Macao Polytechnic University, Macao 999078, China; Engineering Research Centre of Applied Technology on Machine Translation and Artificial Intelligence, Macao Polytechnic University, Macao 999078, China

## Abstract

Predicting analytical spectra from molecular structure and elucidating unknown structures from experimental measurements are inverse facets of molecular physics, yet existing methods separate forward simulation from inverse retrieval and isolate optical and nuclear magnetic resonance spectroscopies from tandem mass spectrometry. First-principles quantum-chemical solvers cannot scale to candidate-library verification, whereas unidirectional contrastive retrievers cannot simulate candidate spectra to falsify close structural isomers. Here we introduce SpectJEPA, a bidirectional molecular–spectral foundation model pretrained across more than 670,000 leakage-isolated 3D molecular geometries and paired tandem mass, infrared, ^1^H, ^13^C and 2D heteronuclear single-quantum coherence nuclear magnetic resonance spectra within a dual-task Joint Embedding Predictive Architecture. Pairing amplitude-budgeted peak-cluster latent prediction with isotropic Gaussian sketching across observed, hidden and missing modality states learns structural invariants rather than baseline noise. Across seven analytical modalities, SpectJEPA surpasses specialized baselines in tandem mass and unseen ultraviolet–visible simulation, synthesizes physically valid Euclidean-equivariant Raman normal modes, and accelerates multi-spectrum calculation by four to five orders of magnitude over density functional theory. In unconstrained library retrieval without molecular-formula filtering, SpectJEPA outperforms SECS across every single- and multi-spectrum subset while closed-loop forward verification eliminates nearly half of residual single-spectrum isomer errors. The learned representations transfer across physical regimes from nuclear magnetic resonance pretraining to blind mass-spectrometry elucidation, guide library-free de novo molecular evolution in under four seconds per query, rank four revised natural products first, and uncover undocumented deposition errors across public Chemotion records.

## Introduction

Characterizing how electromagnetic radiation and collisional energy interact with matter underpins organic synthesis, natural-product discovery and metabolomics. In daily practice, chemists confront two coupled inverse problems: predicting observable spectra from a candidate molecular structure (forward simulation) and inferring an unknown structure from sparse, noisy analytical measurements (inverse elucidation). Although both tasks are governed by the same underlying Hamiltonian and bond-connectivity topology, computational chemistry and machine learning have developed them along disconnected tracks.

First, forward spectral simulation and inverse structure elucidation rely on incompatible computational paradigms. Quantum-chemical calculations, including density functional theory (DFT)^[1]^, gauge-including atomic orbitals for nuclear shielding and quantum-chemical mass spectrometry (QCxMS)^[2]^, predict vibrational, optical, nuclear magnetic resonance (NMR) and fragmentation spectra from first principles, but require minutes to hours per medium-sized molecule^[3,4]^. That computational cost precludes on-the-fly verification across large candidate libraries or iterative de novo structure hypotheses. Conversely, deep retrieval and fingerprint-prediction architectures such as SECS^[5]^, DreaMS^[6]^, MIST^[7]^ and SIRIUS^[8,9]^ rank millions of candidates in milliseconds, yet rely on unidirectional global similarity without an internal forward simulator. When constitutional or positional regioisomers cluster within narrow cosine margins, retrieval-only models cannot synthesize the implied spectra of top-ranked candidates to check peak-by-peak physical consistency against the query.

Second, current spectroscopic machine-learning models remain partitioned by physical regime and vulnerable to intensity-space artifacts. Equilibrium spectroscopies including infrared (IR), Raman, ultraviolet–visible (UV–Vis) absorption and NMR probe ground-state or electronic response tensors^[3,4]^, whereas tandem mass spectrometry (MS/MS) records non-equilibrium gas-phase bond cleavage^[6,7,10,11]^. Existing neural simulators^[3,10]^ and pretraining frameworks^[6,12,13]^ treat these regimes in isolation. Furthermore, self-supervised approaches that reconstruct raw spectral waveforms expend model capacity on baseline drift, line-shape broadening and unmasked deuterated solvent spikes, whereas uniform random span masking frequently erases all diagnostic resonances in sparse ^13^C NMR or 2D heteronuclear single-quantum coherence (2D HSQC) spectra.

Here we introduce SpectJEPA, a bidirectional molecular–spectral foundation model trained via dual-task Joint Embedding Predictive Architecture (JEPA)^[14–16]^ learning across more than 670,000 leakage-isolated 3D molecular geometries^[17]^ and five analytical spectroscopies: MS/MS, IR, ^1^H NMR, ^13^C NMR and 2D HSQC. Rather than reconstructing noisy raw waveforms or relying solely on instance-contrastive negatives^[18]^, SpectJEPA pairs intra-modal latent prediction under amplitude-budgeted peak-cluster masking with three-state cross-modal latent regression regularized by Sketch-based Isotropic Gaussian Regularization (SIGReg)^[15,16]^. Across seven forward simulation regimes^[3,10,19]^, unconstrained multimodal retrieval^[5]^, blind corruption stress tests, controlled pretraining ablations, zero-overlap experimental Chemotion NMR^[20]^ and CANOPUS/CASMI MS/MS transfer^[9,11,21]^, library-free GraphGA de novo evolution^[22]^, disputed natural-product revisions^[23–30]^ and repository-wide Chemotion auditing, co-grounding 3D geometry and heterogeneous spectra in one predictive latent space unifies rapid spectrum synthesis with self-verifying structure elucidation.

## Results

### Co-grounding 3D geometry and heterogeneous spectra

Learning generalizable molecular–spectral representations must overcome three structural obstacles: diagnostic peaks in analytical spectra are sparse and span orders of magnitude in intensity, real laboratory records rarely contain all complementary spectroscopies simultaneously, and reconstructing raw spectral profiles memorizes solvent lines and instrument broadening. SpectJEPA addresses these constraints within a modular six-modality backbone (Fig. 1a–c and ’Modality-native encoders and three-state cross-modal fusion’ in Methods). A 15-layer 3D conformational transformer^[17]^ encodes atomic coordinates and chemical environments into atom-level tokens and a molecular summary vector, paired with a Fourier-peak transformer initialized from DreaMS^[6]^ for tandem MS/MS and four modality-native raw-spectrum encoders for IR, ^1^H NMR, ^13^C NMR and 2D HSQC that preserve localized physical-axis tokens alongside global embeddings. To guarantee strict evaluation integrity across our curated pretraining corpus, we excluded every connectivity hash matching the nearly 110,000 validation and test molecules across all downstream benchmarks at the stereochemistry-agnostic InChIKey14 level, retaining more than 670,000 clean training molecules alongside an isolated internal-monitor split (Methods and Supplementary Note 1).

**Fig. 1.**
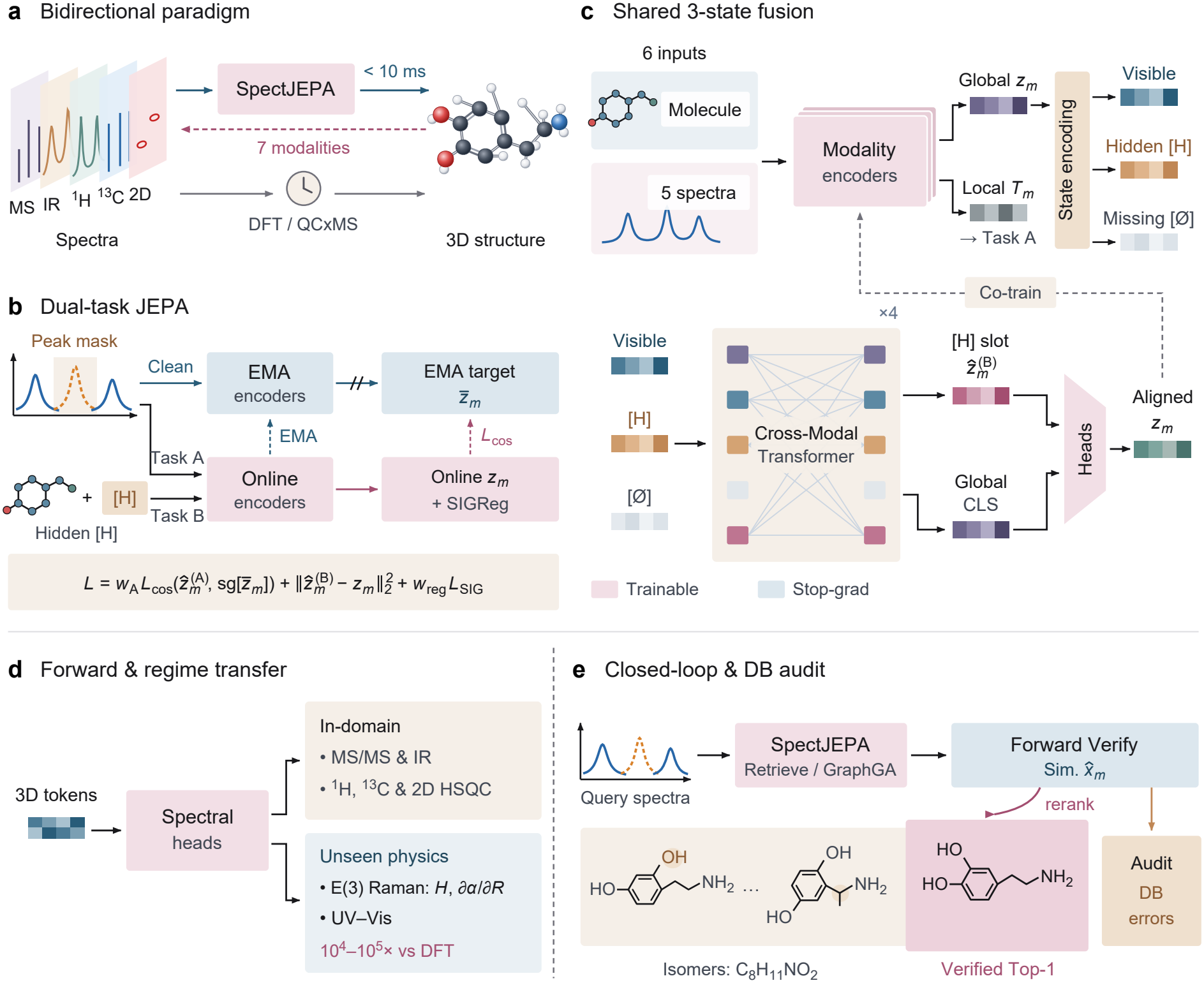
Dual-task JEPA pretraining and bidirectional spectroscopic architecture in SpectJEPA. **a**, Bidirectional foundation paradigm uniting millisecond 3D structure-to-spectrum simulation across seven analytical modalities (< 10 ms forward pass; 10^4^–10^5^× faster than first-principles DFT and QCxMS) with inverse spectrum-to-structure elucidation and closed-loop verification. **b**, Dual-task online JEPA objective pairing intra-modal cosine prediction from amplitude-budgeted peak-cluster masked spectra against stop-gradient EMA targets derived from clean unmasked inputs (Task A) with cross-modal squared-*L*_2_ regression toward un-detached online targets regularized by Sketch-based Isotropic Gaussian Regularization (SIGReg; Task B). **c**, Modular six-modality encoder backbone emitting global embeddings and localized physical-axis tokens into explicit three-state modality slots (observed, artificially hidden [H] and natively missing [Ø]) before a four-block Cross-Modal Transformer. **d**, Forward spectral synthesis across five in-domain modalities and unseen optical and vibrational regimes via E(3)-equivariant Hessian and polarizability-derivative normal-mode diagonalization. **e**, Closed-loop structure elucidation coupling candidate-bank retrieval and library-free GraphGA evolution of exact-formula regioisomers (C_8_H_11_NO_2_) with on-the-fly forward spectral falsification and repository-wide self-consistency auditing. DFT, density functional theory; EMA, exponential moving average; HSQC, heteronuclear single-quantum coherence; IR, infrared; JEPA, Joint Embedding Predictive Architecture; MS/MS, tandem mass spectrometry; NMR, nuclear magnetic resonance; QCxMS, quantum-chemical mass spectrometry; SIGReg, Sketch-based Isotropic Gaussian Regularization; UV–Vis, ultraviolet–visible.

To extract local spectral semantics without waveform reconstruction, an intra-modal objective (Task A; Fig. 1b and ’Dual-task JEPA pretraining and regularization’ in Methods) performs amplitude-budgeted peak-cluster prediction in latent space. Uniform span masking frequently deletes every informative peak in sparse ^13^C NMR or 2D HSQC spectra, turning local prediction into ungrounded guessing. We instead group contiguous above-noise peaks into multiplet clusters and sample masks under the constraint that at least one intact multiplet and at least 50% of baseline-subtracted signal energy remain visible, normalizing intensities strictly over unmasked regions before mapping visible tokens toward the stop-gradient exponential moving average (EMA) representation of the clean, unmasked modality.

To couple heterogeneous spectroscopies with 3D geometry without discarding incomplete records, a cross-modal objective (Task B; Fig. 1b,c) assigns each modality slot an explicit three-state embedding distinguishing observed inputs, artificially hidden targets and natively missing views prior to a four-block Cross-Modal Transformer. During six-modality pretraining, SpectJEPA alternates symmetrically between predicting observed spectra from 3D geometry and predicting 3D geometry from observed spectra while conditioning hidden MS/MS query slots strictly on known acquisition metadata. Hidden-slot predictions minimize squared *L*_2_ error against un-detached online targets, while SIGReg^[15,16]^ sketches unnormalized online embeddings along random projections to prevent dimensional collapse without negative pairs. After pretraining, this shared backbone branches into millisecond forward spectral heads (Fig. 1d) and multimodal inverse retrieval coupled with closed-loop forward verification, library-free de novo evolution and repository auditing (Fig. 1e), motivating a direct test of whether one 3D representation can synthesize spectra across distinct quantum-chemical regimes.

### Millisecond spectrum simulation across seven regimes

We first evaluated whether the pretrained 3D molecular backbone supports forward spectrum simulation across non-equilibrium collisional fragmentation, vibrational spectroscopy, scalar and 2D NMR, and electronic excitations absent from pretraining, selecting each downstream checkpoint strictly on validation splits (Fig. 2a, Supplementary Fig. 1 and Supplementary Table 1). On experimental Orbitrap HCD tandem mass spectra from NIST-20 spanning more than 31,000 test spectra across over 2,600 scaffold-split molecules conditioned on precursor *m*/*z*, adduct and collision energy, SpectJEPA reaches a molecule-averaged cosine similarity of 0.722, outperforming retrained MassFormer^[10]^ at 0.706 and surpassing direct adaptation of the identical 3D Uni-Mol backbone without dual-task pretraining at 0.718 (Fig. 2a). Mirror overlays on held-out steroid C_21_H_30_O_3_ confirm that SpectJEPA captures energy-resolved fragmentation physics, reproducing water-loss ions at 13 eV with a cosine similarity of 0.967 and deep ring-cleavage fragments at 59 eV with a cosine similarity of 0.938 (Fig. 2d). Extrapolating to electronic absorption spectra absent from pretraining across more than 6,500 held-out QM9S molecules^[3,19]^ over 1.5–13.5 eV, SpectJEPA attains a mean cosine similarity of 0.947 and a pooled *R*^2^ of 0.869, surpassing the full E(3)-equivariant DetaNet architecture^[3]^ at 0.929 cosine and 0.846 *R*^2^ under the matched all-hydrogen protocol (Fig. 2a,b).

**Fig. 2.**
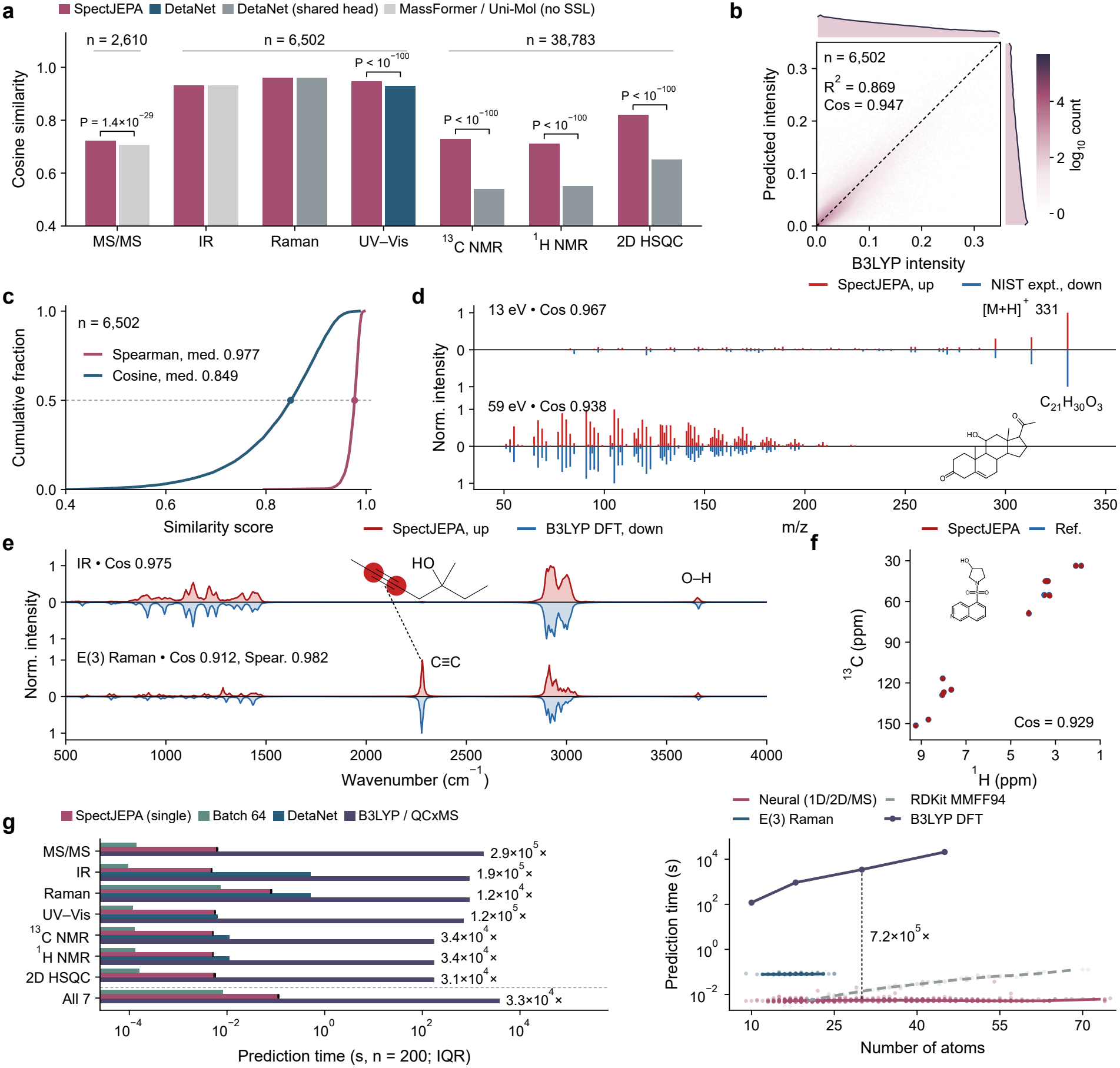
Forward spectrum simulation across seven analytical modalities and computational scaling. **a**, Held-out test-set mean cosine similarity across seven spectroscopic simulation tasks comparing SpectJEPA with retrained MassFormer (NIST-20 MS/MS; *n* = 2,610 scaffold-split molecules, 31,713 spectra; *P* = 1.4 × 10^−29^), an unpretrained 3D Uni-Mol control on MS/MS (*P* = 3.8 × 10^−6^) and IR (*n* = 6,502 molecules), full DetaNet (QM9S UV–Vis; *n* = 6,502 molecules; *P* < 10^−100^) and DetaNet shared-head adaptations across direct Raman (*n* = 6,502 molecules) and ^13^C NMR, ^1^H NMR and 2D HSQC (*n* = 38,783 molecules each; all *P* < 10^−100^; two-sided Wilcoxon signed-rank tests). **b**, Square 2D logarithmic density parity plot with marginal kernel densities comparing predicted and B3LYP oscillator strengths across *n* = 6,502 held-out QM9S molecules (240 bins over 1.5–13.5 eV; pooled *R*^2^ = 0.869, mean cosine = 0.947; dashed line, *y* = *x*). **c**, Empirical cumulative distribution functions (ECDFs) of Spearman rank correlation (median 0.977) and cosine similarity (median 0.849) for physics-based E(3)-equivariant Raman normal-mode synthesis across *n* = 6,502 held-out QM9S molecules (100% valid non-negative eigensolutions). **d**, Collision-energy-conditioned Orbitrap HCD MS/MS mirror spectra (SpectJEPA upward, crimson; NIST experimental downward, royal blue) for held-out steroid C_21_H_30_O_3_ at 13 eV (cosine 0.967) and 59 eV (cosine 0.938). **e**, Vibrational mirror spectra for held-out internal alkyne 3-methylhept-5-yn-3-ol (C_8_H_14_O) comparing SpectJEPA (upward, crimson) against B3LYP (downward, royal blue) for IR (cosine 0.975) and E(3) Raman (cosine 0.912, Spearman 0.982). **f**, Square 2D ^1^H–^13^C HSQC (512 × 512) contour overlay comparing SpectJEPA predicted (crimson) and reference (royal blue) cross-peaks for held-out C_13_H_14_N_2_O_3_S (cosine 0.929). **g**, Single-molecule RTX 5090 forward runtime (left; median and interquartile range whiskers across *n* = 200 stratified molecules per modality in FP32, plus batch-64 throughput and speedups over DFT/QCxMS) and per-molecule latency scaling versus total atom count (right; *n* = 200 molecules). ECDF, empirical cumulative distribution function; FP32, 32-bit floating point; HCD, higher-energy collisional dissociation; IQR, interquartile range.

To guarantee physical validity in vibrational Raman synthesis, we coupled the pretrained backbone to an E(3)-equivariant spherical-harmonic tensor readout^[3]^ predicting atomic and interatomic Hessian blocks alongside polarizability derivatives, followed by 64-bit mass-weighted normal-mode diagonalization (Supplementary Note 2). Across the entire held-out QM9S test set, the predicted Hessians produce 100% non-negative vibrational eigensolutions with a median Spearman correlation of 0.977 and a median cosine similarity of 0.849 (Fig. 2c). In matched direct-head evaluations on identical QM9S and SECS splits (Supplementary Fig. 1a–d), SpectJEPA achieves a cosine similarity of 0.961 on direct Raman and exceeds DetaNet shared-head adaptations by wide margins on ^13^C NMR at 0.729 versus 0.540, ^1^H NMR at 0.710 versus 0.550 and 2D HSQC at 0.820 versus 0.651, while matching the ground-state IR control at 0.932 versus 0.931 (Fig. 2a). On held-out internal alkyne 3-methylhept-5-yn-3-ol (C_8_H_14_O), SpectJEPA respects quantum-mechanical selection rules by separating the polar O–H stretch in IR with a cosine similarity of 0.975 from the symmetric C≡C stretch in E(3) Raman with a cosine similarity of 0.912 (Fig. 2e), and accurately reconstructs 512 × 512 2D HSQC cross-peaks at 0.929 cosine similarity (Fig. 2f).

All seven forward simulations execute in milliseconds on a single NVIDIA RTX 5090 GPU (Fig. 2g, Supplementary Fig. 1f and Supplementary Table 1). Single-molecule forward passes require median latencies of 4.8–6.2 ms for MS/MS, IR, UV–Vis and NMR modalities, and 79.9 ms for complete E(3) Hessian diagonalization. Simulating all seven modalities requires 112.4 ms for neural inference and eigensolving, or 142.3 ms end to end starting from SMILES with 3D MMFF94 conformer generation^[31]^. These runtimes accelerate quantum-chemical calculation by four to five orders of magnitude, delivering a 3.3 × 10^4^-fold neural speedup and a 2.6 × 10^4^-fold end-to-end speedup over combined QM9 DFT and QCxMS workflows and reaching 7.2 × 10^5^-fold over B3LYP/def2-TZVP for 30-atom structures (Fig. 2g). Compressing multi-regime simulation into milliseconds converts forward synthesis from an offline bottleneck into an interactive verifier for inverse candidate ranking.

### Closed-loop verification resolves isomers in blind retrieval

We next tested whether shared molecular–spectral representations improve unconstrained structure retrieval and whether pairing millisecond forward simulation with inverse ranking eliminates residual isomer errors (Fig. 3, Supplementary Fig. 2 and Supplementary Table 2). Evaluated across the unconstrained SECS test bank of nearly 39,000 molecules^[5]^ without molecular-formula or mass pre-filtering, SpectJEPA consistently outperforms protocol-matched SECS baselines on all four single-spectrum tasks, cutting relative Top-1 error rates by 38–63% and reaching 98.29% on IR, 99.07% on ^13^C NMR, 98.96% on ^1^H NMR and 99.24% on 2D HSQC, exceeding SECS by 1.04 to 1.55 percentage points (Fig. 3a).

**Fig. 3.**
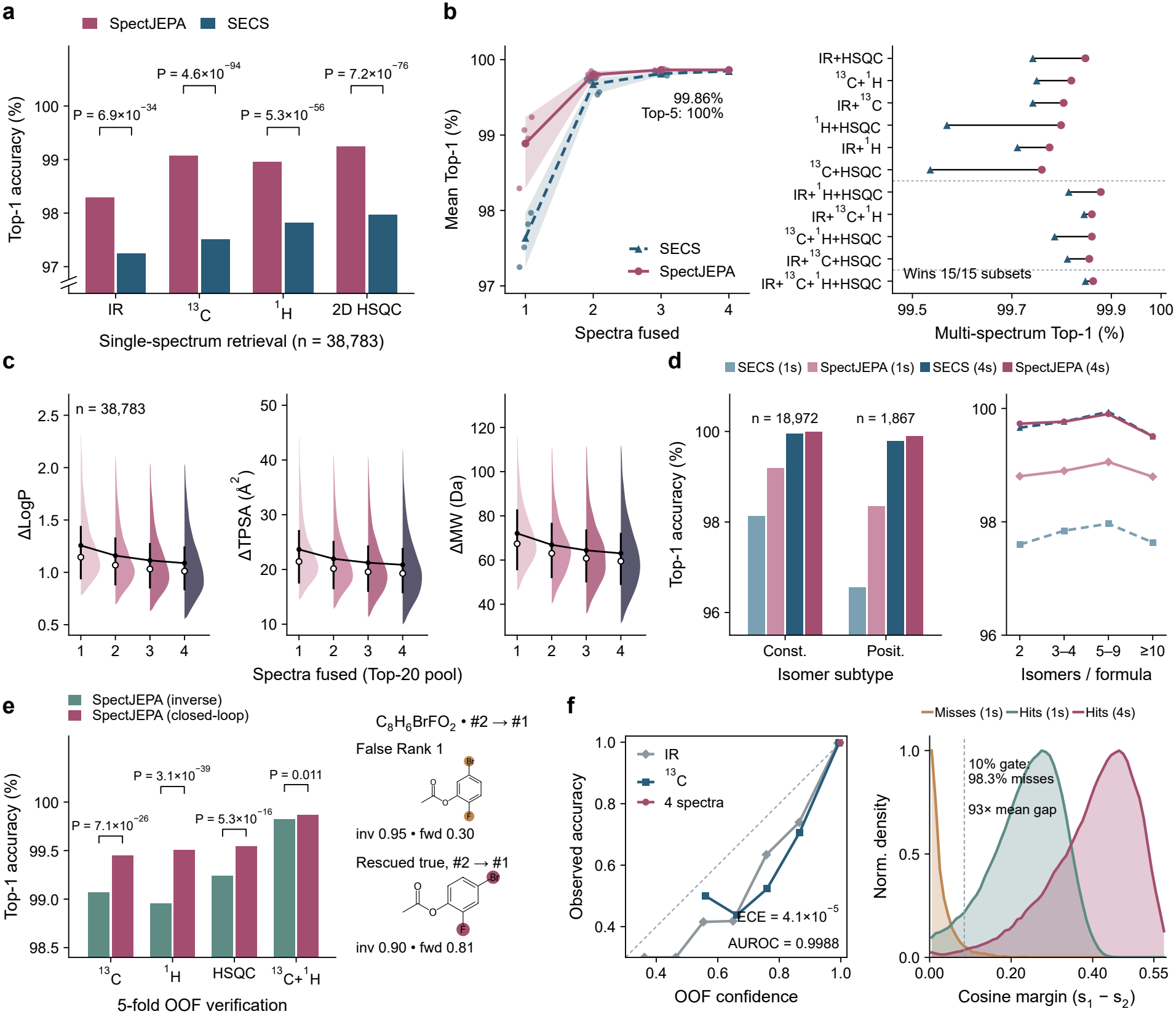
Unconstrained single- and multi-spectrum retrieval, isomer resolution and closed-loop verification. **a**, Held-out Top-1 exact-SMILES retrieval accuracy across *n* = 38,783 unconstrained SECS test queries without formula filtering, comparing SpectJEPA with protocol-matched SECS baselines across IR (*P* = 6.9 × 10^−34^), ^13^C NMR (*P* = 4.6 × 10^−94^), ^1^H NMR (*P* = 5.3 × 10^−56^) and 2D HSQC (*P* = 7.2 × 10^−76^; two-sided exact McNemar tests). **b**, Modality-cardinality scaling from one to four spectra (left; arithmetic mean across subsets: 98.89 ± 0.36% versus 97.64 ± 0.28% at one spectrum, two-sided Wilcoxon signed-rank *P* < 10^−100^; 99.80 ± 0.03% at two, 99.86 ± 0.01% at three and 99.86% at four, mean ± s.d.) and head-to-head Top-1 comparison across all 11 multi-spectrum combinations (right; SpectJEPA wins 15 of 15 subsets). **c**, Top-20 candidate-pool physicochemical spread (ΔLogP, ΔTPSA and ΔMW; half-violins show kernel density, internal bars indicate median and interquartile range across *n* = 38,783 queries) contracting monotonically from one to four spectra. **d**, Same-formula planar isomer disambiguation across non-unique-formula queries stratified into constitutional (*n* = 18,972) and positional regioisomers (*n* = 1,867; left) and by formula pool size across all *n* = 20,939 non-unique-formula queries (right). **e**, Five-fold formula-grouped out-of-fold bidirectional reranking over Top-20 candidates (left; *n* = 38,783 queries for ^13^C NMR, *P* = 7.1 × 10^−26^; ^1^H NMR, *P* = 3.1 × 10^−39^; and ^13^C+^1^H NMR, *P* = 0.011; *n* = 3,878 bottom-10% margin-gated queries for 2D HSQC, *P* = 5.3 × 10^−16^; two-sided exact McNemar tests) and regioisomer rescue in C_8_H_6_BrFO_2_ (right). **f**, Square out-of-fold reliability diagram (left; four-spectrum ECE = 4.1 × 10^−5^, error-detection AUROC = 0.9988) and rank-1 minus rank-2 cosine margin distributions (right; 93-fold mean margin separation). AUROC, area under the receiver operating characteristic curve; ECE, expected calibration error; MW, molecular weight; OOF, out-of-fold; TPSA, topological polar surface area.

Fusing complementary spectra via unweighted pairwise cosine averaging yields monotonic gains across all 15 non-empty single- and multi-spectrum subsets (Fig. 3b and Supplementary Fig. 2a). SpectJEPA exceeds SECS on all 15 combinations, rising from a single-spectrum mean Top-1 accuracy of 98.89% compared with 97.64% for SECS to 99.80% across two-spectrum pairs, 99.86% across three-spectrum triplets and 99.86% with all four spectra, where Top-5 accuracy reaches 100.00%. Evaluated by planar connectivity at the InChIKey14 level, four-spectrum retrieval reaches 99.982%, committing only 7 skeletal mistakes across the nearly 39,000 queries compared with 22 for SECS. Among the 53 exact-SMILES misses at four spectra, 46 occur within stereoisomeric pairs, corresponding to 54.0% Top-1 accuracy across 100 chiral queries and reflecting the physical invariance of achiral IR and NMR spectra to mirror-image enantiomers as an internal check against dataset leakage.

As complementary modalities accumulate, Top-20 candidate pools contract sharply in physicochemical dispersion, with mean molecular-weight spread dropping from 72.1 to 63.0 Da while structural Tanimoto similarity rises (Fig. 3c). Across the nearly 21,000 test queries sharing a molecular formula with at least one other bank molecule, four-spectrum SpectJEPA resolves 99.99% of constitutional isomers and 99.89% of positional regioisomers, sustaining over 99.5% Top-1 accuracy even in formula pools of ten or more isomers (Fig. 3d).

To falsify residual single-spectrum misrankings among close isomers, we activated closed-loop forward spectral verification over the Top-20 inverse candidates under five-fold formula-grouped cross-validation (Fig. 3e). Blending inverse cosine similarity with forward simulated spectral agreement eliminates 40–53% of single-spectrum misses across modalities, raising ^13^C NMR Top-1 accuracy to 99.45% and ^1^H NMR to 99.50%. On representative bromofluoro-substituted regioisomer C_8_H_6_BrFO_2_, forward ^13^C NMR simulation separates the true substitution pattern at 0.81 cosine similarity from the false top match at 0.30 (Fig. 3e). Furthermore, out-of-fold logistic calibration on top similarity and the top-two cosine margin *s*_1_ − *s*_2_ achieves an expected calibration error of 4.1 × 10^−5^ and an error-detection AUROC of 0.9988 at four spectra, separating hits from misses by a 93-fold mean margin gap between 0.4045 and 0.0044 (Fig. 3f and Supplementary Fig. 2b). Triggering forward verification strictly on the lowest 10% margin decile intercepts 98.3% of all 2D HSQC errors without label access and lifts 2D HSQC Top-1 accuracy to 99.54% at one-tenth of full reranking cost (Supplementary Fig. 2c), prompting a mechanistic test of why latent pretraining withstands severe spectral corruption.

### Noise resilience and cross-regime physical transfer

To test whether dual-task JEPA pretraining learns intrinsic molecular–spectral invariants rather than memorizing clean peak templates, we performed blind corruption stress tests, fixed-budget 20,000-step ablations and unsupervised physical alignment probes (Fig. 4, Supplementary Fig. 3, Supplementary Note 3 and Supplementary Table 3). Tested blindly without mask-channel hints across the nearly 39,000-molecule SECS candidate bank (Fig. 4a,b), SpectJEPA retains substantially higher accuracy than contrastively trained SECS. After 25% random ^13^C NMR peak deletion simulating missing weak quaternary carbons, SECS falls to 46.44% whereas blind SpectJEPA maintains 65.98%, a 19.54-percentage-point lead that holds across every contiguous ^13^C NMR and 64 cm^−1^ IR occlusion level. Under unmasked experimental interferences, when a residual CDCl_3_ solvent triplet perturbs ^13^C NMR, blind SpectJEPA retains 57.18% versus 30.94% for SECS and reaches 98.39% with explicit solvent masking, while under dual-solvent excision plus 15% peak loss it leads by 16.65 percentage points (Fig. 4b). Progressing from continuous span masking to binary 512-bin shifts and amplitude-budgeted peak-cluster JEPA delivers a cumulative 22.84-percentage-point gain on clean ^13^C NMR retrieval (Fig. 4c).

**Fig. 4.**
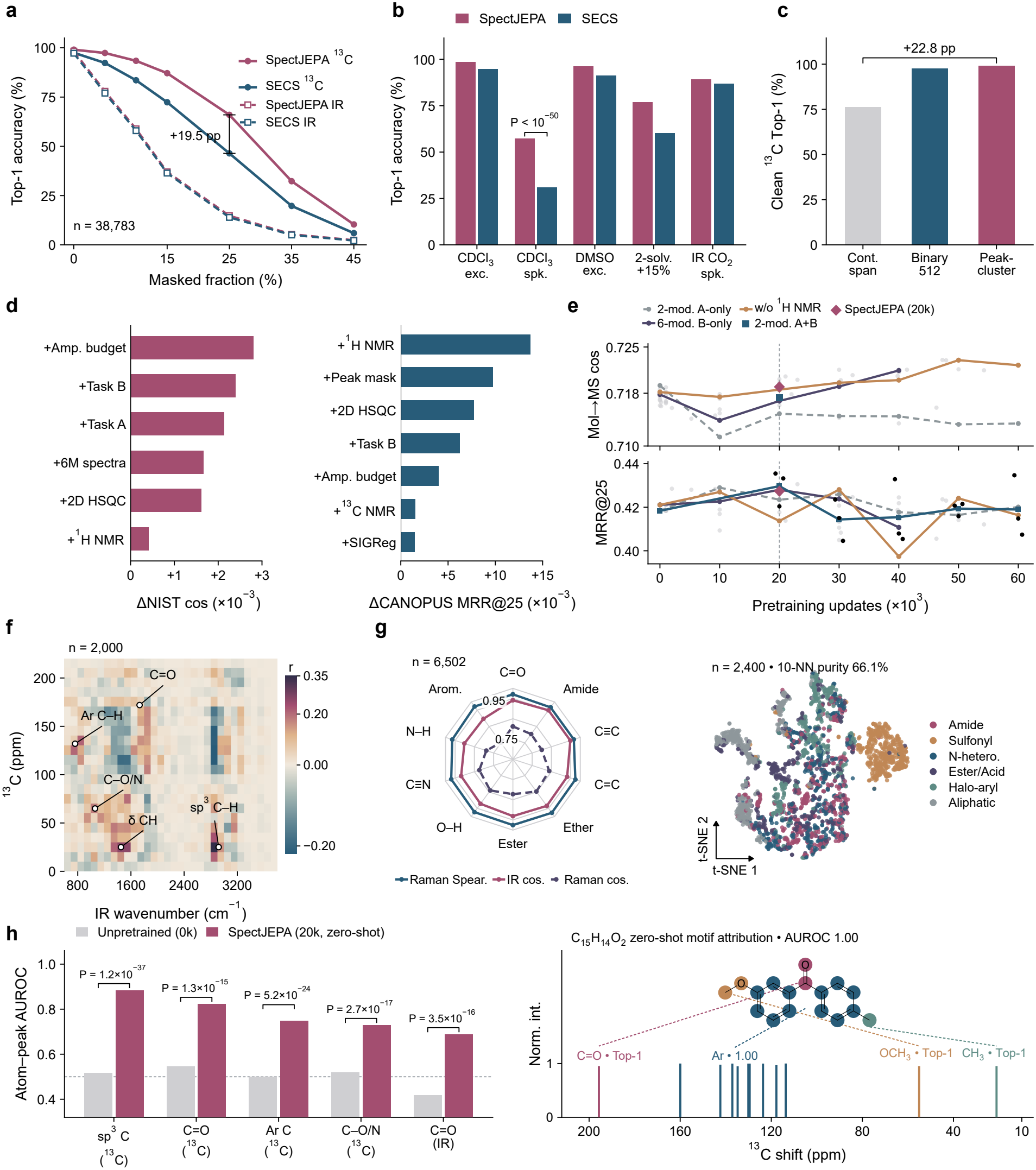
Spectral corruption resilience, controlled 20,000-step ablations and zero-shot atom-to-peak physical attribution. **a**, Blind Top-1 exact-SMILES retrieval accuracy across *n* = 38,783 unconstrained SECS test queries under random ^13^C NMR peak dropout (0–45%) and contiguous 64 cm^−1^ IR span occlusion without test-time mask hints. **b**, Blind Top-1 retrieval accuracy across *n* = 38,783 queries under NMR solvent perturbations (CDCl_3_ excision, unmasked CDCl_3_ spike, DMSO-*d*_6_ excision and dual-solvent excision plus 15% peak dropout) and atmospheric IR CO_2_ interference (two-sided exact McNemar *P* < 10^−50^ on unmasked CDCl_3_ spike). **c**, Clean ^13^C NMR Top-1 progression across *n* = 38,783 queries from continuous span masking to binary 512-bin shifts and amplitude-budgeted peak-cluster SpectJEPA (+22.84 percentage points). **d**, Controlled marginal contributions at 20,000 updates on forward NIST-20 MS/MS cosine (left; ×10^−3^, *n* = 2,610 molecules) and three-fold blind CANOPUS MS/MS MRR@25 (right; ×10^−3^, *n* = 2,438 queries). **e**, Pretraining trajectories across 71 checkpoints (0–60,000 updates; vertical dashed line marks 20,000 updates; points show all 71 evaluated checkpoints across ablation trajectories) tracking forward NIST MS/MS cosine (top) and inverse CANOPUS MRR@25 (bottom). **f**, Square unsupervised cross-modal saliency correlation matrix between 100 cm^−1^ IR bands and 10 ppm ^13^C NMR bins across *n* = 2,000 test molecules (shuffled max |*r*| = 0.065). **g**, Ten-class functional-group radar of IR cosine and E(3) Raman Spearman/cosine across *n* = 6,502 QM9S molecules (left) and frameless square t-SNE manifold of frozen 20,000-step embeddings across six chemical superclasses (right; *n* = 2,400 molecules, 10-NN purity = 66.1%). **h**, Zero-shot self-supervised atom-to-peak motif localization AUROC across *n* = 300 multi-functional test molecules comparing frozen 20,000-step SpectJEPA against 0-step initialization (left; sp^3^ C in ^13^C NMR, *P* = 1.2 × 10^−37^; C=O in ^13^C NMR, *P* = 1.3 × 10^−15^; aromatic C in ^13^C NMR, *P* = 5.2 × 10^−24^; heteroatom-adjacent C–O/N in ^13^C NMR, *P* = 2.7 × 10^−17^; and C=O stretch in IR, *P* = 3.5 × 10^−16^; two-sided Wilcoxon signed-rank tests; dashed line, 0.50) and single-molecule motif-to-resonance attribution on held-out C_15_H_14_O_2_ (right). AUROC, area under the receiver operating characteristic curve; MRR, mean reciprocal rank; NN, nearest neighbour; t-SNE, t-distributed stochastic neighbour embedding.

Controlled ablations initiated from identical 3D Uni-Mol and DreaMS weights at exactly 20,000 updates isolate each architectural component on NIST forward MS/MS generation and three-fold CANOPUS MS/MS retrieval (Fig. 4d, Supplementary Fig. 3a,b and Supplementary Table 3). The two objectives exhibit a clean division of labor: on forward MS/MS synthesis, enforcing the 50% visible amplitude budget adds 2.81 × 10^−3^ cosine similarity, cross-modal Task B adds 2.40 × 10^−3^, intra-modal Task A adds 2.13 × 10^−3^ and six-modality scaling adds 1.67 × 10^−3^; on blind CANOPUS retrieval, peak-cluster masking over contiguous span masking adds 9.72 × 10^−3^ in MRR@25, Task B adds 6.24 × 10^−3^, the amplitude budget adds 3.97 × 10^−3^ and SIGReg adds 1.48 × 10^−3^. Removing individual NMR branches from pretraining reveals cross-regime physical transfer even when zero NMR spectra enter downstream MS/MS inference: co-training with ^1^H NMR, 2D HSQC and ^13^C NMR boosts blind single-spectrum CANOPUS MRR@25 by 13.68 × 10^−3^, 7.75 × 10^−3^ and 1.53 × 10^−3^, respectively, while 2D HSQC simultaneously lifts forward MS/MS cosine by 1.62 × 10^−3^. Moreover, under frozen-backbone evaluation across the full SECS test bank, the four-block cross-modal readout outperforms linear mean pooling by 2.63-fold across all 15 modality subsets while advancing monotonically from 0 to 20,000 pretraining updates across one to four spectra (Supplementary Note 3). Tracking all 71 checkpoints from 0 to 60,000 updates identifies 20,000 updates as the multi-task sweet spot balancing forward fidelity and retrieval precision (Fig. 4e).

Without explicit chemical rules or atom-level shift assignments, pretrained representations spontaneously align with spectroscopic selection laws and localize functional resonances to individual 3D atoms (Fig. 4f–h). Band-wise input ablation across 2,000 test molecules between 100 cm^−1^ IR windows and 10 ppm ^13^C NMR bins uncovers structured cross-modal saliency correlations with a maximum |*r*| of 0.345 compared with 0.065 for shuffled molecule pairs, pairing aliphatic C–H stretches at 2,800–2,900 cm^−1^ with 10–40 ppm carbons, aromatic out-of-plane bends with 120–140 ppm carbons, and C–O/C–N stretches with 60–70 ppm shifts (Fig. 4f). Across ten functional classes in QM9S (Fig. 4g), E(3) Raman rank correlation remains uniform between 0.965 and 0.977 while IR-minus-Raman differentials reflect dipolar versus polarizability selection rules, and frozen 20,000-step molecular embeddings preserve chemical superclass geometry with a 10-nearest-neighbour purity of 66.1% compared with 36.7% after instance-contrastive fine-tuning (Fig. 4g and Supplementary Fig. 3c). Furthermore, coupling one-hop 3D atomic masking with spectral window occlusion in the frozen 20,000-step backbone localizes resonances to their true functional atoms zero-shot across 300 multi-functional test molecules, lifting atom–peak AUROC markedly from near-chance 0-step initialization at 0.42–0.55 to 0.884 on aliphatic sp^3^ carbons with a median of 0.938, 0.823 on ^13^C carbonyls, 0.688 on IR carbonyl stretches, 0.748 on aromatic carbons and 0.729 on heteroatom-adjacent carbons (Fig. 4h).

### Sample-efficient transfer to experimental NMR and MS/MS

Because pretraining relied primarily on simulated IR and NMR spectra alongside NIST MS/MS, we tested domain transfer on two strictly isolated experimental benchmarks with zero InChIKey14 overlap against the SpectJEPA pretraining corpus: public Chemotion solution NMR^[20]^, evaluated across 301 paired test molecules and an expanded 3,000-candidate search bank, and blind CANOPUS and CASMI tandem MS/MS^[9,11,21]^ (Fig. 5, Supplementary Fig. 4, Methods and Supplementary Table 4). Evaluated zero-shot on uncleaned Chemotion ^13^C NMR spectra retaining experimental solvent peaks, SpectJEPA surpasses SECS by 10.0 percentage points on the 301-molecule bank at 57.1% versus 47.2%, and by 9.0 percentage points on the 3,000-candidate bank at 35.5% versus 26.6% (Fig. 5a). Physics-augmented adaptation using simulated corruptions alone raises ^13^C NMR accuracy to 69.8% without using any experimental spectrum. Along three-seed experimental fine-tuning curves up to nearly 1,900 training spectra (Fig. 5b), SpectJEPA matches full-data SECS accuracy of 72.65% on 301 candidates and 63.79% on 3,000 candidates using only 250 or 500 experimental spectra, requiring 7.5-fold and 3.7-fold fewer labelled acquisitions, and extends full-data accuracy to 75.2% on 301 candidates and 69.3% on 3,000 candidates, far above from-scratch baselines at 1.3–18.7%.

**Fig. 5.**
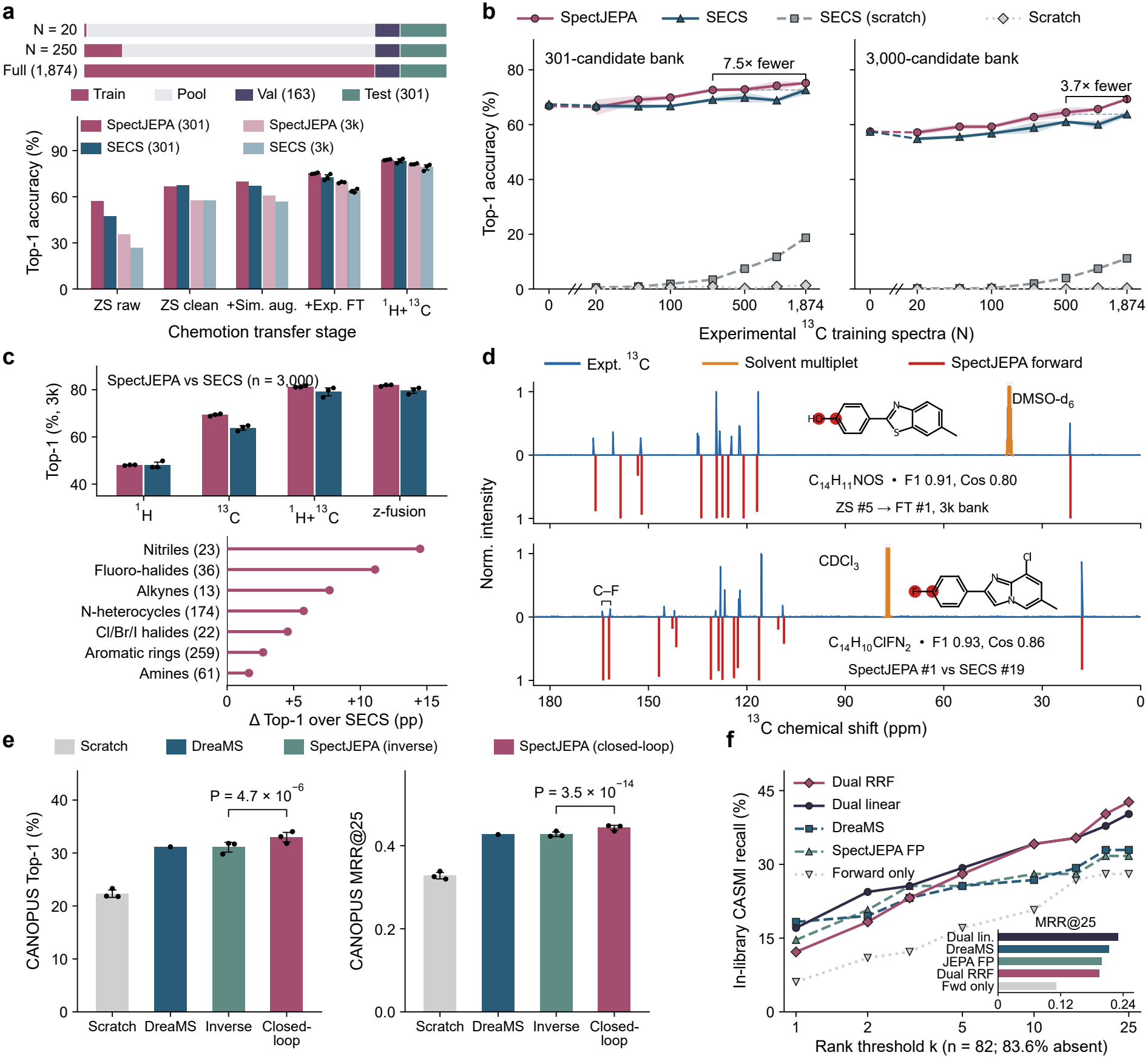
Sample-efficient transfer to experimental Chemotion NMR and blind CANOPUS and CASMI MS/MS. **a**, Partition composition (top) and experimental Chemotion NMR transfer accuracy (bottom; *n* = 301 paired test molecules and 3,000-candidate search bank, zero InChIKey14 overlap with SpectJEPA pretraining) across raw zero-shot, solvent-cleaned zero-shot, physics-augmented simulation, full experimental fine-tuning (75.2 ± 0.4% on 301 bank; 69.3 ± 0.4% on 3,000 bank) and equal-weight ^1^H+^13^C fusion (84.1 ± 0.3% versus 83.4 ± 1.2% for SECS; bars show mean ± s.d. with overlaid points across *n* = 3 independent seeds). **b**, Experimental ^13^C NMR sample-efficiency curves from *N* = 0 to 1,874 labelled spectra on the 301-molecule (left) and 3,000-molecule (right) banks (lines and shaded bands indicate mean ± s.d. across *n* = 3 seeds). **c**, Experimental multi-spectrum scaling on the 3,000-candidate Chemotion bank (top; ^1^H 48.1 ± 0.2%, ^13^C 69.3 ± 0.4%, equal fusion 81.3 ± 0.3% and *z*-score fusion 81.8 ± 0.3% versus SECS 79.1 ± 1.7% and 79.6 ± 1.1%; mean ± s.d., *n* = 3 seeds) and Top-1 advantages (SpectJEPA minus SECS, percentage points) across major ring and proton-sparse functional groups (bottom). **d**, Solute-normalized experimental ^13^C NMR spectra (upward, royal blue; residual DMSO-*d*_6_ and CDCl_3_ multiplets in ochre) mirrored against forward SpectJEPA predictions (downward, crimson) for held-out C_14_H_11_NOS (peak F1 = 0.91, soft cosine 0.80; rank 5 to 1 on 3,000 bank) and C_14_H_10_ClFN_2_ (peak F1 = 0.93, soft cosine 0.86, including the C–F doublet; raw rank 1 versus SECS rank 19). **e**, Three-fold blind CANOPUS MS/MS Top-1 accuracy (left) and MRR@25 (right) across 9.22 million exact-formula PubChem candidates (*n* = 2,438 queries across 3 folds; bars and whiskers show mean ± s.d. with fold values overlaid: Scratch 22.31 ± 0.70%, DreaMS 31.17%, SpectJEPA inverse 31.10 ± 0.92%, and SpectJEPA closed-loop forward reranking 32.98 ± 0.91%, two-sided exact McNemar *P* = 4.7 × 10^−6^; MRR@25 0.443 ± 0.006, two-sided Wilcoxon *P* = 3.5 × 10^−14^). **f**, In-library cumulative Top-*k* recall (*k* = 1–25) and MRR@25 inset across *n* = 82 library-covered blind CASMI queries (9.64 million candidates; 83.6% of the 500 blind unknowns absent from bank). RRF, reciprocal-rank fusion.

Extending experimental transfer to ^1^H NMR with BatchNorm-consistent checkpointing reaches 60.8% mean Top-1 accuracy versus 60.2% for SECS (Fig. 5a and Supplementary Fig. 4b). Fusing experimental ^1^H and ^13^C NMR scores achieves 84.1% mean Top-1 accuracy and 94.0% Top-5 accuracy on the 301-molecule bank compared with 83.4% Top-1 for SECS, rising further to 85.1% when augmented with multi-source experimental ^1^H training and forward reranking compared with 82.4% for reranked Chemotion SECS (Supplementary Fig. 4c and Supplementary Table 4). On the 3,000-candidate search bank, accuracy scales from 48.1% on ^1^H NMR and 69.3% on ^13^C NMR to 81.3% under equal-weight fusion and 81.8% under *z*-score fusion, outperforming SECS at 79.1% and 79.6% under the respective protocols (Fig. 5c). Stratified across chemical motifs (Fig. 5c and Supplementary Fig. 4a), SpectJEPA leads SECS across major ring systems and proton-sparse groups, gaining 14.5 percentage points on nitriles, 11.1 on fluoro-halides, 7.7 on alkynes and 5.7 on nitrogen heterocycles. Mirror overlays on held-out benzothiazole C_14_H_11_NOS and chloro-fluoro-imidazopyridine C_14_H_10_ClFN_2_ confirm one-to-one carbon shift alignment with peak F1 scores of 0.91 and 0.93 alongside complete immunity to DMSO-*d*_6_ and CDCl_3_ solvent multiplets (Fig. 5d).

Bidirectional verification similarly breaks past the unidirectional retrieval ceiling on experimental tandem MS/MS (Fig. 5e,f). Across three-fold blind CANOPUS retrieval over 9.2 million exact-formula PubChem candidates, standalone SpectJEPA inverse retrieval attains 31.10% mean Top-1 accuracy and an MRR@25 of 0.427, matching specialist DreaMS pretraining^[6]^ at 31.17% Top-1 and 0.427 MRR@25 and exceeding the identical architecture trained from scratch at 22.31% Top-1 and 0.328 MRR@25. Activating collision-energy-conditioned forward MS/MS simulation over the Top-25 inverse candidates, tuned strictly on validation queries disjoint from NIST, lifts CANOPUS mean Top-1 accuracy by 1.88 percentage points to 32.98% and raises MRR@25 by 0.016 to 0.443 (Fig. 5e), surpassing both standalone retrieval and official DreaMS. On the 500-query blind CASMI challenge across more than 9.6 million candidates (Fig. 5f), dual reciprocal-rank fusion lifts Top-25 recall across library-covered queries (*n* = 82) by 9.8 percentage points from 32.9% for DreaMS and 31.7% for fingerprint retrieval to 42.7%, corresponding to 7.0% versus 5.4% across all 500 queries, while leave-one-out linear fusion attains the highest MRR@25 at 0.231 versus 0.212 in-library and 0.038 versus 0.035 overall. Crucially, 83.6% of blind CASMI unknowns lack any ground-truth entry in a library exceeding 9.6 million compounds, underscoring the necessity of library-free de novo structure generation.

### De novo elucidation, structural revision and data auditing

Finally, we examined whether closing the inverse–forward loop enables library-free de novo structure elucidation, arbitrates historically misassigned natural products and audits public spectral repositories (Fig. 6, Supplementary Figs. 5, 6 and Supplementary Table 5). Because novel metabolites and synthetic intermediates often lie outside structure libraries, we coupled SpectJEPA with a graph-based genetic algorithm (GraphGA)^[22]^ to evolve molecular topologies from scratch with zero candidate-bank access (Fig. 6a,b and Supplementary Fig. 5). Initialized strictly from distant pretraining-isolated training structures with Morgan Tanimoto similarity at most 0.35 and 0.0% initial hits across 240 stratified unseen test molecules spanning 8–17 heavy atoms, 20-generation SpectJEPA evolution reaches 55.8% closed-loop and 56.7% inverse exact Top-1 recovery compared with 48.3% for unidirectional SECS-GA, alongside mean Tanimoto similarity of 0.649–0.652 versus 0.604 (Fig. 6a). Single-query evolution completes in a median of 3.58 s with an interquartile range of 3.47–3.91 s, running 1.0 × 10^5^-fold faster than B3LYP DFT across 400 evolved conformers. Crucially, whereas unidirectional guidance saturates on small scaffolds, closed-loop 3D forward ^13^C NMR verification doubles exact topological recovery from 20.0% to 40.0% in the isomer-dense 14–17 heavy-atom stratum and reaches 50.0% versus 41.7% overall on the 60-query benchmark, escaping epoxide–imine traps on bicyclic C_12_H_15_NO_3_ (Fig. 6a and Supplementary Fig. 5a). Evaluated zero-shot directly on real experimental Chemotion ^13^C NMR spectra across 64 held-out organic queries without experimental training or bank lookup, SpectJEPA recovers 28.6–35.7% of exact structures up to 13 heavy atoms compared with 14.3% for SECS-GA (Fig. 6a) and reconstructs complex 15–17 heavy-atom heterocycles such as C_14_H_11_FN_2_ and C_13_H_10_N_2_ at rank 1 where unidirectional evolution stalls in regioisomeric traps (Fig. 6b and Supplementary Table 5).

**Fig. 6.**
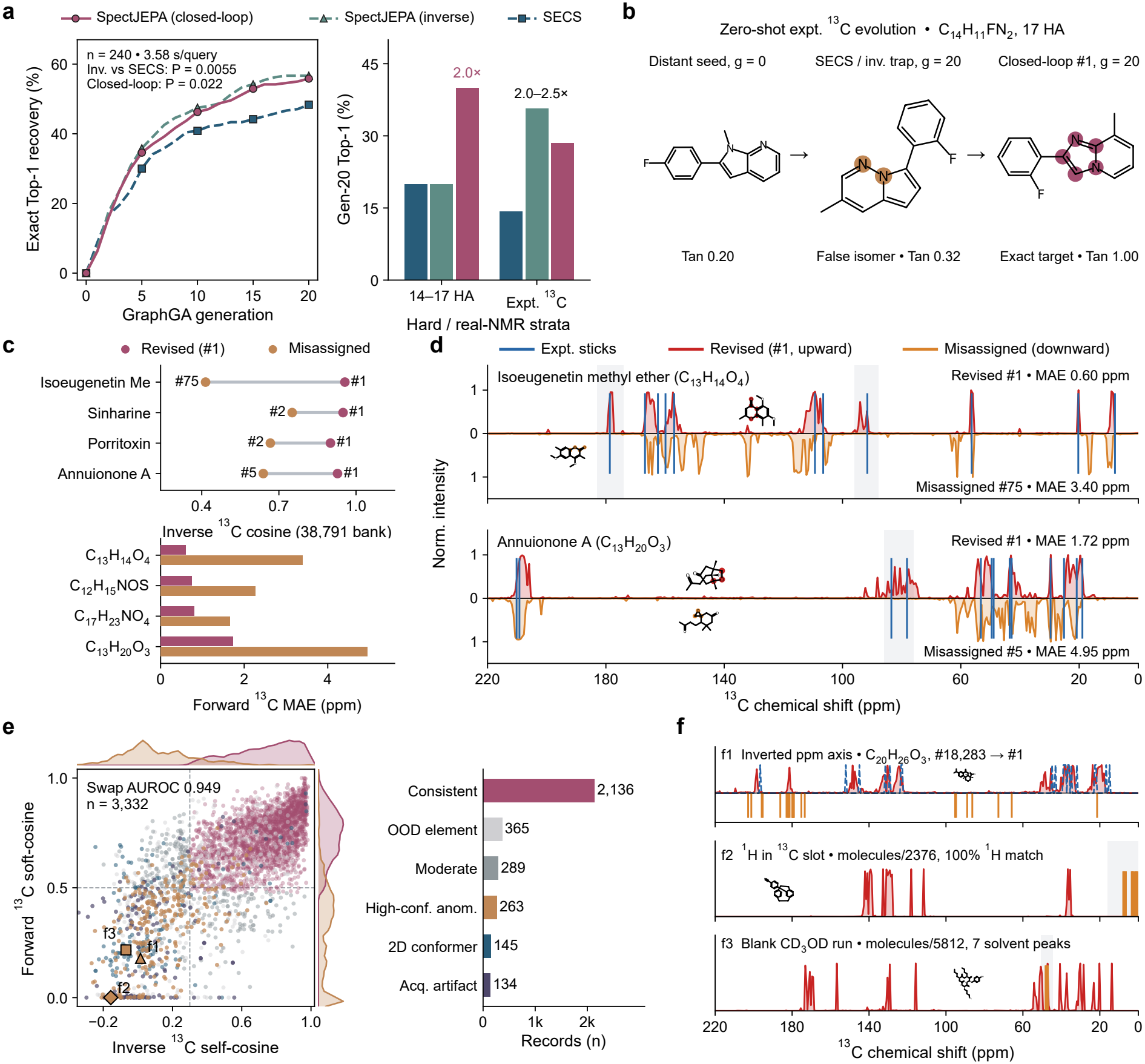
Library-free GraphGA de novo elucidation, natural-product structural revision and Chemotion repository auditing. **a**, Library-free GraphGA de novo evolution initialized strictly from distant training-split seeds (Morgan Tanimoto ≤ 0.35, 0% initial hits, zero candidate-bank lookup), showing Generation 0–20 Exact Top-1 topological recovery across *n* = 240 stratified unseen test molecules (left; 55.8% closed-loop and 56.7% inverse versus 48.3% for SECS, two-sided exact McNemar *P* = 0.022 and *P* = 0.0055; median 3.58 s, IQR 3.47–3.91 s per query) and Generation-20 Top-1 recovery on the 60-query benchmark’s isomer-dense 14–17 heavy-atom stratum (*n* = 15; 40.0% versus 20.0%) and zero-shot real experimental Chemotion ^13^C NMR queries up to 13 heavy atoms (*n* = 14; 28.6–35.7% versus 14.3%; right). **b**, Zero-shot real experimental Chemotion ^13^C NMR evolutionary trace on 17-heavy-atom target C_14_H_11_FN_2_, where closed-loop forward ^13^C NMR verification escapes unidirectional pyrazolopyridine isomer traps (bronze) to recover the exact imidazopyridine structure at rank 1 (berry-plum). **c**, Unconstrained inverse ^13^C NMR cosine similarity and rank across 38,791 candidates (top; all *n* = 4 revised structures rank #1) paired with forward one-to-one Hungarian peak-matching MAE (bottom) across four historically misassigned natural products. **d**, Experimental literature ^13^C NMR shifts (vertical royal-blue sticks) mirrored against forward SpectJEPA predictions for the revised (upward, crimson) and originally misassigned (downward, ochre) structures of isoeugenetin methyl ether (C_13_H_14_O_4_) and annuionone A (C_13_H_20_O_3_). **e**, Square 2D self-consistency audit scatter with marginal kernel densities across all *n* = 3,332 public Chemotion ^13^C NMR records in a 41,568-structure reference pool (left; synthetic swap AUROC = 0.949, AUPRC = 0.914) and repository-wide audit category counts (right). **f**, Three verified Chemotion repository errors surfaced by top audit alerts: an inverted ppm axis rescued from rank 18,283 to rank 1 upon reversal (f1), a ^1^H NMR peak list uploaded into a ^13^C NMR slot (f2) and a blank CD_3_OD solvent acquisition (f3). AUPRC, area under the precision–recall curve; GA, genetic algorithm; HA, heavy atoms; MAE, mean absolute error.

We next evaluated four natural products whose published structures required revision through total synthesis: isoeugenetin methyl ether (C_13_H_14_O_4_)^[23,24]^, sinharine (C_12_H_15_NOS)^[25,26]^, porritoxin (C_17_H_23_NO_4_)^[27,28]^ and annuionone A (C_13_H_20_O_3_)^[29,30]^. Searching solely from experimental ^13^C NMR shifts across nearly 39,000 unconstrained candidates without formula filtering places all four revised structures at rank 1, whereas the originally misassigned structures drop to ranks 75, 2, 2 and 5 (Fig. 6c). Forward ^13^C NMR simulation reduces Hungarian peak-matching mean absolute error (MAE) by 2.1- to 5.7-fold down to 0.60–1.72 ppm across all four natural products (Fig. 6c), pinpointing the diagnostic pyrone shift errors in isoeugenetin methyl ether, bridged-ether shifts in annuionone A (Fig. 6d), and sulfur-amide and benzoxazocine shifts in sinharine and porritoxin (Supplementary Fig. 6a,b).

Scaling bidirectional verification to repository-wide quality control, we combined inverse ^13^C NMR self-cosine across a reference library of more than 41,500 structures with forward ^13^C NMR soft-cosine agreement to scan more than 3,300 public Chemotion ^13^C NMR records^[20]^ (Fig. 6e and Supplementary Fig. 6c,d). The two directions serve complementary roles: inverse library screening detects whole-molecule structure swaps with an AUROC of 0.949 and an AUPRC of 0.914 alongside a bidirectional AUROC of 0.946, whereas reference-free forward simulation pinpoints physical root causes across unindexed or corrupted acquisitions. Across the live repository, the audit verifies 64.1% of depositions as physically consistent while flagging 263 high-confidence organic anomalies and 134 acquisition artifacts, with all 397 flagged records compiled in Supplementary Data 1 (Fig. 6e).

Inspecting the highest-priority alerts against live Chemotion depositions confirmed three classes of undocumented error (Fig. 6f). Seven records had inverted chemical-shift axes, exemplified by C_20_H_26_O_3_ whose deposited self-cosine of 0.02 below rank 18,000 jumps to 0.67 at rank 1 once the ppm axis is reversed (Fig. 6f, f1). Six records contained ^1^H NMR peak lists uploaded into ^13^C NMR fields, which multi-nucleus forward simulation verified via 100% forward ^1^H peak agreement within 0–16 ppm alongside 56 functional-group shift contradictions (Fig. 6f, f2), and 64 acquisition artifacts captured blank CD_3_OD solvent runs devoid of solute carbon signals (Fig. 6f, f3). Pairing fast inverse lookup with quantitative forward simulation thus establishes a zero-experiment engine for de novo elucidation, structural arbitration and automated repository curation.

## Discussion

SpectJEPA demonstrates that 3D molecular geometry and spectroscopies spanning equilibrium vibrational modes, nuclear magnetic shielding, electronic excitations and collisional mass fragmentation operate coherently in one predictive latent space across over 670,000 molecules. Rather than treating spectrum simulation and structure elucidation as disconnected pipelines, SpectJEPA unifies them as bidirectional projections of a shared molecular–spectral representation, pairing millisecond candidate ranking with on-demand forward spectral falsification.

Three mechanistic principles explain why this unified design transfers across physical regimes and noisy laboratory acquisitions. First, training local spectral encoders under amplitude-budgeted peak-cluster masking toward slowly updated EMA representations prevents baseline drift and line-width memorization, accounting for the strong blind resilience to peak dropout, residual CDCl_3_ spikes and raw Chemotion NMR traces. Second, three-state cross-modal regression transfers structural constraints across physical mechanisms even when downstream inference receives a single modality: co-pretraining with ^1^H NMR and 2D HSQC improves blind single-spectrum CANOPUS MS/MS retrieval, reflecting how local C–H connectivity and electronic shielding regularities constrain gas-phase fragmentation pathways. Third, coupling an E(3)-equivariant derivative readout with analytical normal-mode eigensynthesis guarantees non-negative vibrational solutions while accelerating seven-modality simulation by four to five orders of magnitude over first-principles quantum chemistry.

Several limitations define concrete avenues for next-generation spectroscopic foundation models. First, remaining errors in multi-spectrum planar elucidation arise predominantly from mirror-image stereoisomers because standard achiral IR and solution NMR spectra are invariant under spatial inversion; incorporating chiroptical modalities such as vibrational and electronic circular dichroism alongside ion-mobility collision cross-sections provides a direct physical path toward absolute configuration assignment. Second, solution chemical shifts and UV–Vis bands vary with dielectric medium, protonation state and conformational ensembles; conditioning forward and cross-modal heads on explicit solvent descriptors, pH and Boltzmann-weighted conformer pools will tighten experimental accuracy on flexible macrocycles and protic media. Third, whereas discrete GraphGA search already demonstrates millisecond closed-loop de novo recovery on medium-sized organic molecules, backpropagating differentiable forward spectral likelihoods directly into 3D equivariant flow-matching or diffusion generators will extend library-free elucidation to higher-molecular-weight natural products.

In immediate practice, SpectJEPA offers an open computational resource for synthetic chemistry, metabolomics and repository stewardship^[11,13,20]^. As robotic synthesis platforms and open electronic laboratory notebooks deposit spectra at growing throughput, unflagged axis inversions, nucleus mislabelling and blank solvent runs silently corrupt community training sets. Deploying SpectJEPA’s pretraining and bidirectional verification workflow alongside the curated Chemotion quality-control catalogue provides a scalable safeguard for automated structure verification and spectral data hygiene.

## Methods

### Pretraining corpus and molecular isolation

#### Connectivity-disjoint pretraining curation

All paired pretraining molecules and spectra in the SpectJEPA corpus were curated under stereochemistry-agnostic InChIKey14 connectivity isolation so that no 2D molecular graph present in any downstream validation or test partition entered pretraining. Across the protected downstream registry spanning SECS^[5]^, NIST-20 scaffold splits^[10]^, CANOPUS^[9]^, CASMI^[11]^, Chemotion experimental splits^[20]^ and QM9S optical and vibrational DFT benchmarks^[3,19]^, nearly 110,000 unique InChIKey14 hashes were excluded prior to materializing pretraining splits, leaving more than 670,000 clean training molecules and approximately 13,600 internal-monitor molecules with verified zero connectivity overlap against all evaluation sets. As in the SECS and DreaMS baselines, the 3D molecular and MS/MS encoders initialize from publicly released community checkpoints^[6,17]^ prior to dual-task pretraining.

#### Downstream multimodal partitions

Multimodal retrieval and forward NMR benchmarks followed the consistent SECS release^[5]^, comprising approximately 702,000 training molecules across IR, ^1^H NMR, ^13^C NMR and 2D HSQC, approximately 39,000 validation queries and 38,783 held-out test queries with complete four-modality coverage and fixed candidate ordering. Natively unrecorded modalities in training entries were tagged explicitly as missing rather than zero-imputed.

### Modality-native encoders and three-state cross-modal fusion

#### Molecular and tandem mass-spectral encoders

SpectJEPA comprises six online encoders across 3D molecular structure, MS/MS, IR, ^1^H NMR, ^13^C NMR and 2D HSQC, each outputting localized physical-axis tokens, token validity masks and an unnormalized 512-dimensional global vector. Molecular 3D conformers generated via RDKit ETKDGv3^[31]^ and MMFF94 minimization pass through a 15-layer Uni-Mol transformer^[17]^ (width 512, 64 attention heads, up to 256 heavy atoms, or all atoms including explicit hydrogens on author-aligned QM9S tasks) with a trainable multilayer global adapter. Tandem MS/MS peak lists pass through a 7-layer Fourier-peak transformer initialized from DreaMS^[6]^ (width 1,024, 8 heads, up to 60 fragment peaks, floating-point mass Fourier features and a trainable global adapter).

#### Vibrational and NMR raw-spectrum encoders

Infrared spectra cropped to 600.1–3,799.9 cm^−1^ (1,600 points) are encoded by a 4-layer 1D convolutional network with an explicit mask channel and visible-only min–max scaling into 100 wavenumber tokens. Solution ^1^H NMR spectra (10,000 points spanning 10.0 to −2.0 ppm) pass through a 45-block squeeze-and-excitation 1D residual network and 32-head self-attention into 128 chemical-shift tokens using staged activation checkpointing. Sparse ^13^C NMR shift lists are discretized into 512 left-closed bins over 0–300 ppm and projected across pairwise intervals into 128 tokens with group normalization to prevent batch-statistic leakage. Rasterized 512 × 512 2D ^1^H–^13^C HSQC maps pass through a 25-block 2D residual network and 16-head self-attention into a 16 × 16 spatial token grid.

#### Three-state cross-modal fusion

Prior to cross-modal attention, every modality slot receives one of three learned state embeddings distinguishing observed inputs, artificially hidden prediction targets and natively missing modalities. A four-block Cross-Modal Transformer (width 512, 8 heads) attends across a learnable summary token, observed 512-D modality vectors and hidden target queries while masking natively missing slots to emit hidden-slot predictions and a fused representation. Lightweight two-layer intra-modal predictors (width 256) map visible local tokens to intra-modal latent predictions. Whenever MS/MS serves as an artificially hidden target, 16-dimensional acquisition metadata (precursor *m*/*z*, normalized and raw collision energy in eV, adduct class, instrument family, fragmentation mode and ion polarity) condition only the hidden query slot without exposing target peaks.

### Dual-task JEPA pretraining and regularization

#### Composite objective and optimization schedule

Pretraining minimizes *L*_pretrain_ = *w*_A_*L*_A_ + *L*_B_ + *w*_reg_*L*_SIG_, where *w*_A_ ramps linearly from 0.1 to 0.3 over the first 10,000 optimizer updates and *w*_reg_ = 0.7. Optimization uses AdamW (peak learning rate 5 × 10^−4^ with cosine decay, weight decay 0.01, gradient norm clipping at 1.0, BF16 mixed precision and global batch size 128 across four GPUs). Under protected warmup scheduling, initialized Uni-Mol and DreaMS backbones remain frozen for the first 1,000 adapter updates before unfreezing at a 5 × 10^−6^ learning rate over a 500-step ramp. Clean online targets are evaluated deterministically with dropout disabled while retaining full autograd graphs for Task B and SIGReg.

#### Amplitude-budgeted peak-cluster masking

For intra-modal prediction (Task A), raw intensities are masked prior to normalization. Signal peaks exceeding 0.05 of baseline-subtracted maximum intensity are grouped into contiguous multiplet clusters (64-point tolerance for ^1^H NMR, adjacent bins for ^13^C NMR and 1-patch neighbourhoods for 2D HSQC). Candidate contiguous masks (minimum widths of 128 points for ^1^H NMR, 4 bins for ^13^C NMR and 16 × 16 patches for 2D HSQC; up to 24 rejection-sampling draws) are accepted only when at least one intact multiplet cluster and at least 50% of total baseline-subtracted signal energy remain unmasked. Visible tokens predict *L*_2_-normalized cosine targets from stop-gradient EMA encoders updated strictly after each optimizer step (EMA decay 0.996).

#### Cross-modal latent regression and SIGReg

For cross-modal prediction (Task B), each molecule’s observed modalities are partitioned symmetrically (50/50) during six-modality pretraining between structure-to-observed-spectra and observed-spectra-to-structure directions, minimizing squared *L*_2_ error against unnormalized online representations (scaled by 0.5 across multi-spectrum targets to match bimodal loss magnitude). SIGReg^[15,16]^ projects unnormalized online globals onto 1,024 random unit vectors per step and penalizes univariate Epps–Pulley deviations from a standard Gaussian across all distributed ranks. Downstream tasks initialize from the validation-selected checkpoint per protocol (internal-monitor approximately 8,200-step checkpoint for SECS NMR retrieval and forward NMR/optical heads, 10,000-step six-modality checkpoint for SECS IR, 20,000-step checkpoint for controlled ablations and CANOPUS retrieval, and validation-selected 60,000-step checkpoint for peak NIST MS/MS generation; full provenance in Supplementary Tables 1–4).

### Forward simulation and E(3)-equivariant Raman synthesis

#### Fragmentation and electronic absorption decoders

Forward models attach lightweight heads to the pretrained 3D molecular encoder, selecting checkpoints strictly on validation loss. On the MassFormer NIST-20 Orbitrap HCD scaffold split^[10]^ (approximately 170,000 training, nearly 40,000 validation and 31,713 test spectra across 2,610 molecules), the molecular vector concatenated with 16-D acquisition metadata drives a four-block gated residual NEIMS MLP (width 1,000, precursor masking and three-step FLAG adversarial perturbations), evaluated by square-root-max cosine similarity over 1,001 *m*/*z* bins (0–1,000 Da). On QM9S UV–Vis absorption^[3]^ (approximately 115,000 training, 6,300 validation and 6,502 test molecules), an all-hydrogen atomic and global readout predicts 240 Gaussian-broadened oscillator-strength bins across 1.5–13.5 eV (Gaussian *σ* = 0.5 eV, learning rate 10^−4^).

#### Equivariant Hessian and Raman eigensynthesis

For physical Raman synthesis on QM9S, an E(3)-equivariant spherical-harmonic Bessel interaction head (three layers, angular momentum *l* = 0–3, 5 Å cutoff, key-bias gauge stabilization and analytic zero-distance expansion) predicts on-site 3 × 3 atomic Hessian blocks, pairwise 3 × 3 interatomic force-constant blocks and *N* × 3 × 6 polarizability derivatives. Symmetrized mass-weighted Hessians are diagonalized in FP64 after projecting out six translational and rotational modes; vibrational frequencies are scaled by 0.965, Raman activities are contracted via the Placzek polarizability chain rule, and Lorentzian broadening (12 cm^−1^ full-width at half-maximum across 500–4,000 cm^−1^) yields continuous spectra. Matched direct heads for Raman, IR, ^13^C NMR, ^1^H NMR and 2D HSQC were benchmarked against DetaNet shared-head and unpretrained Uni-Mol controls on identical splits. Single-molecule (batch 1) and batched (batch 64) wall-clock latencies were benchmarked across 200 stratified molecules per modality on an uncontended NVIDIA RTX 5090 GPU.

### Inverse retrieval, multimodal fusion and calibration

#### Unconstrained single- and multi-spectrum retrieval

Single-spectrum retrievers for IR, ^13^C NMR, ^1^H NMR and 2D HSQC project modality-native spectral encoders (pairing protocol-matched BatchNorm/Sigmoid ^1^H NMR and 2D HSQC heads with the pretrained 3D SpectJEPA molecular encoder) into *L*_2_-normalized embedding spaces (512-D for IR and ^13^C NMR; 1,024-D for ^1^H NMR and 2D HSQC) and optimize symmetric InfoNCE loss (temperature 0.07, global batch 512 via two-GPU gradient caching, AdamW learning rate 10^−4^, early-stopping patience 3 on full validation loss). Held-out evaluation computes exact FP32 cosine similarities across all 38,783 × 38,783 query–candidate pairs without formula or mass filtering. Multimodal retrieval across all 15 non-empty modality subsets averages per-modality cosine matrices with equal weights^[5]^.

#### Isomer stratification, closed-loop reranking and calibration

Queries sharing a non-unique molecular formula in the test bank (*n* = 20,939) are stratified into constitutional isomers (distinct 2D connectivity), positional regioisomers (identical heavy-atom skeleton with permuted substituent positions) and stereoisomers (*n* = 100 chiral queries sharing identical InChIKey14 connectivity). Closed-loop reranking rescores Top-20 inverse candidates via (1 − *α*) *s*_ret_ + *α s*_fwd_, selecting *α* via five-fold formula-grouped out-of-fold validation. Margin-gated 2D HSQC verification evaluates forward spectra strictly on queries in the bottom 10% of observed (*s*_1_ − *s*_2_) margins (< 0.085). Out-of-fold logistic calibration on (*s*_1_, *s*_1_ − *s*_2_) quantifies expected calibration error across ten equal-width bins and error-detection AUROC.

### Robustness, experimental transfer and repository auditing

#### Blind corruption probes and interpretability

Frozen SECS and SpectJEPA retrievers were evaluated blindly across all 38,783 candidates under random ^13^C NMR peak dropout (5–45%), contiguous ^13^C NMR and 64 cm^−1^ IR span occlusions, unmasked CDCl_3_ triplet spikes (76.6–77.6 ppm), CDCl_3_ and DMSO-*d*_6_ window excisions, dual-solvent loss with 15% peak dropout, and atmospheric CO_2_ IR bands (2,335 and 2,360 cm^−1^). Unsupervised IR–^13^C saliency correlations computed Pearson *r* across 2,000 test molecules between self-cosine drops under 100 cm^−1^ IR and 10 ppm ^13^C NMR occlusions versus shuffled controls; manifold organization measured 512-D cosine 10-nearest-neighbour purity across six chemical superclasses (*n* = 2,400). Zero-shot single-molecule atom–peak attribution evaluated *n* = 300 stratified multi-functional held-out test molecules (10–20 heavy atoms) on frozen 20,000-step and 0-step SpectJEPA checkpoints by averaging bidirectional cosine alignment between one-hop 3D atomic masking shifts and ^13^C NMR or IR characteristic-window occlusion shifts across SMARTS-defined functional motifs.

#### Experimental NMR and MS/MS transfer

Public Chemotion solution NMR records^[20]^ were partitioned with zero InChIKey14 overlap against SpectJEPA pretraining (1,874 ^13^C and 774 ^1^H training records, 163 validation and 301 paired test molecules, plus a 3,000-candidate search bank) and evaluated across raw and solvent-cleaned zero-shot, physics-augmented simulation, and three-seed experimental fine-tuning (*N* = 20–1,874) with BatchNorm-consistent staged checkpointing. Blind MS/MS elucidation evaluated three-fold CANOPUS splits^[9]^ (2,438 held-out test queries across three equal folds against over 9.2 million exact-formula PubChem candidates using up to 100 fragment peaks and a 4,096-bit Morgan fingerprint head; seed 3407 across folds, seeds 3407–3409 for from-scratch controls) and the 500-query CASMI benchmark^[11]^ (over 9.6 million candidates), tuning Top-25 forward MS/MS fusion weights strictly on validation queries disjoint from NIST.

#### Library-free GraphGA evolution, natural products and Chemotion audit

Library-free de novo elucidation coupled GraphGA^[22]^ (population 40, 56 sanitized unstrained offspring per generation over 20 generations via acyclic bond crossover, substituent migration, bond switching and formula-guided mutations) to distant training-split seeds (Morgan Tanimoto ≤ 0.35, 0% initial hits) across stratified unseen test targets (8–17 heavy atoms) and held-out experimental ^13^C NMR queries, rescoring top-20 candidates per generation with on-the-fly RDKit ETKDGv3 conformers and forward ^13^C NMR soft-cosine plus 2-bin peak-F1 agreement (*α* = 0.35). Natural-product revisions ranked experimental literature ^13^C NMR shifts^[23–30]^ across 38,791 unconstrained candidates (38,783 SECS test molecules plus the four revised and four misassigned natural-product structures) alongside one-to-one Hungarian shift MAE. Repository auditing scored all 3,332 public Chemotion ^13^C NMR entries across a 41,568-structure pool (union of SECS test and public Chemotion structures), calibrated swap thresholds on 500 clean synthetic swaps, and verified top alerts against live Chemotion depositions.

### Statistics and reproducibility

#### Sample sizes, independent units and testing conventions

No statistical method was used to predetermine sample size; sample sizes followed complete held-out benchmark partitions or prespecified stratification protocols, with no eligible test queries excluded (including one CANOPUS fold-1 query lacking a positive library candidate, retained in the denominator as a miss). Each held-out molecule or spectral query (exact *n* reported in each figure legend) served as the independent unit of statistical inference. Head-to-head paired comparisons used two-sided exact McNemar tests for binary Top-1 hits and two-sided Wilcoxon signed-rank tests for continuous per-query cosine and reciprocal-rank metrics, with Benjamini–Hochberg false discovery rate (FDR) control applied across multi-group strata. Multi-seed Chemotion transfer (deterministic seeds 42–44), three-fold CANOPUS cross-validation (seeds 3407–3409) and multi-spectrum subset summaries are reported in figure legends and supplementary tables as arithmetic mean ± s.d., whereas skewed latency and candidate-spread distributions are summarized by median and interquartile range (IQR). Blinding was not applicable because all evaluations executed deterministically on fixed quantitative partitions without subjective human scoring. All analyses were executed using Python v3.12.12, PyTorch v2.8.0, RDKit v2024.09.4, NumPy v2.3.5, SciPy v1.17.0, scikit-learn v1.8.0 and Matplotlib v3.10.8.

## Data availability

All benchmark datasets analysed in this study are publicly available from their original repositories: simulated IR, ^1^H NMR, ^13^C NMR and 2D HSQC benchmarks from the SECS corpus^[5]^ (https://github.com/lamalab-org/secs); optical and vibrational DFT benchmarks from QM9S^[3,19]^; open tandem mass-spectrometry benchmarks from CANOPUS/GNPS^[9,21]^ (https://gnps.ucsd.edu/) and MassSpecGym^[11]^ (https://github.com/pluskal-lab/MassSpecGym) alongside licensed NIST-20 reference spectra; and experimental solution NMR depositions from the Chemotion repository^[20]^ (https://www.chemotion-repository.net/). All 397 high-confidence organic anomaly and acquisition-artifact curation records identified in the prospective repository audit are provided in Supplementary Data 1.

## Code availability

All the code is available at GitHub (https://github.com/KazeDog/SpectJEPA).

## Acknowledgements

The work was supported by the National Natural Science Foundation of China (No. 62322112) and the Science and Technology Development Fund of Macau (No. 0133/2024/RIB2).

## Competing interests

The authors declare no competing interests.

## Notes

### Competing Interest Statement

The authors have declared no competing interest.

### Summary of Updates

We have partially rewritten the manuscript.

