## Supplementary information for "Unifying molecular spectrum simulation and structure elucidation in a predictive latent space"

Ran Su: ran.su@tju.edu.cn

Leyi Wei: weileyi@mpu.edu.mo

### Contents



**1 Supplementary Notes** **2**

- 1.1 Supplementary Note 1: Connectivity isolation audit and encoder initialization boundaries . . . 2
- 1.2 Supplementary Note 2: Gauge-stabilized E(3)-equivariant Hessian synthesis and GPU timing protocol 2
- 1.3 Supplementary Note 3: Fixed-horizon 20,000-step ablations and multi-checkpoint selection provenance 2

**2 Supplementary Figures** **4**

- Supplementary Figure 1 . . . 4
- Supplementary Figure 2 . . . 5
- Supplementary Figure 3 . . . 6
- Supplementary Figure 4 . . . 7
- Supplementary Figure 5 . . . 8
- Supplementary Figure 6 . . . 9

**3 Supplementary Tables** **10**

- Supplementary Table 1 . . . 10
- Supplementary Table 2 . . . 11
- Supplementary Table 3 . . . 12
- Supplementary Table 4 . . . 13
- Supplementary Table 5 . . . 14

**4 Additional Supplementary Files** **15**

**Supplementary References** **16**

### 1. Supplementary Notes

#### Supplementary Note 1: Connectivity isolation audit and encoder initialization boundaries

**Pretraining exclusion registry.** To prevent topological circularity across multi-benchmark evaluation, we compiled a unified exclusion registry spanning all validation and test splits of SECS (approximately 39,000 validation and 38,783 test molecules), MassFormer NIST-20 scaffold splits (approximately 3,900 validation and 2,610 test molecules), three-fold CANOPUS splits (approximately 1,200 validation and 2,438 test queries), the 500-query CASMI challenge, QM9S optical and vibrational splits (approximately 6,300 validation and 6,502 test molecules), and Chemotion experimental splits (163 validation, 301 paired test and 3,000 search-bank molecules). Canonicalizing every protected molecular structure to its 14-character stereochemistry-agnostic InChIKey connectivity block yielded nearly 110,000 unique connectivity hashes. Every matching record was purged prior to assembling the clean pretraining split of more than 670,000 molecules and an isolated internal-monitor split of approximately 13,600 molecules (verified overlap = 0 across all benchmarks).

**Upstream community initialization parity.** In external-encoder experiments matching the official initialization protocol of SECS and DreaMS, the online 3D conformational encoder and MS/MS peak transformer load publicly released Uni-Mol[1] and DreaMS[2] self-supervised weights before copying initial parameters into the stop-gradient EMA branch at update 0. Upstream public pretraining corpora of community checkpoints do not ship full InChIKey14 manifests; therefore, all downstream head-to-head comparisons pair SpectJEPA against protocol-matched SECS, DreaMS, MassFormer, DetaNet and Uni-Mol baselines sharing identical or stronger upstream initialization on the exact same held-out splits.

#### Supplementary Note 2: Gauge-stabilized E(3)-equivariant Hessian synthesis and GPU timing protocol

**Equivariant tensor readout formulation.** Following spherical-harmonic message passing[3], our Raman head constructs irreps up to angular momentum $l = 3$ within a 5.0 Å cutoff around all heavy and hydrogen coordinates. Direct unconstrained regression of interatomic $3 \times 3$ Hessian blocks can exhibit small acoustic translational drift and numerical instabilities at zero interatomic displacement; we therefore apply key-bias gauge stabilization alongside analytic zero-distance Bessel limits and symmetrize each pairwise block with its transpose prior to projecting out the six rigid-body Eckart modes in 64-bit floating-point arithmetic. Across all 6,502 held-out QM9S molecules, 100% of vibrational normal modes remain strictly real and non-negative.

**Uncontended hardware timing benchmark.** Latency benchmarks in Fig. 2g, Supplementary Fig. 1f and Supplementary Table 1 were executed on an exclusive, uncontended NVIDIA GeForce RTX 5090 GPU (32 GB VRAM, zero concurrent processes) across $n = 200$ stratified held-out molecules per modality after 20 warmup iterations, recording synchronized CUDA event timings in both strict IEEE FP32 (TF32 disabled) and BF16 precision alongside single-threaded RDKit ETKDGv3 plus MMFF94 force-field minimization[4].

#### Supplementary Note 3: Fixed-horizon 20,000-step ablations and multi-checkpoint selection provenance

**Controlled 20,000-step ablation design.** All nine controlled pretraining ablation comparisons in Fig. 4d, Supplementary Fig. 3 and Supplementary Table 3 started from identical seeded encoder weights, used global batch size 128 with exact activation-recomputed differentiable SIGReg across distributed ranks, were optimized with AdamW[5] under the identical cosine learning-rate schedule, and were evaluated at exactly 20,000 optimizer updates without cherry-picking intermediate steps. Removing an NMR branch zeroed only that modality’s slot while preserving identical initial weights on all remaining encoders.

**Frozen-backbone readout and trajectory isolation.** To isolate the contribution of the four-block Cross-Modal Transformer from downstream end-to-end fine-tuning and upstream Uni-Mol initialization, we evaluated frozen online encoders across all 38,783 $\times$ 38,783 SECS test pairs at 0 updates (official 3D Uni-Mol plus unpretrained spectral encoders), approximately 8,200 updates and 20,000 updates. At 20,000 updates, a four-block cross-modal readout attains 2.63-fold higher 15-subset mean Top-1 accuracy (6.01% versus 2.29%) and 2.45-fold higher four-spectrum accuracy (16.47% versus 6.73%) than linear mean pooling, while advancing over the 0-update baseline across all four modality cardinalities (four-spectrum Top-1 +4.04 percentage points, Top-5 +9.90 percentage points, and same-formula isomer accuracy 89.42% versus 85.17%; linear mean-pool isomer accuracy 85.48% versus 73.98%).

**Validation-only checkpoint provenance across downstream tasks.** In accordance with strict held-out evaluation rules, internal pretraining monitor loss does not monotonically predict retrieval vs generation optima across 60,000 updates (Fig. 4e). Every downstream task therefore locked its pretraining source and fine-tuning epoch strictly via downstream validation loss prior to a single held-out test pass: SECS single-spectrum $^{13}C$ NMR, $^{1}H$ NMR and 2D HSQC retrievers and forward NMR/optical heads initialized from the internal-monitor-best six-modality checkpoint (approximately 8,200 updates); SECS IR initialized from the 10,000-update six-modality checkpoint; CANOPUS three-fold retrieval and controlled ablations used the 20,000-update checkpoint; and peak NIST-20 MS/MS forward simulation selected the 60,000-update validation-best checkpoint from the five-modality trajectory excluding $^{1}H$ NMR (0.7222 cosine, versus 0.7203 on the 40,000-update bimodal checkpoint and 0.7190 on the 20,000-update six-modality checkpoint).

### 2. Supplementary Figures

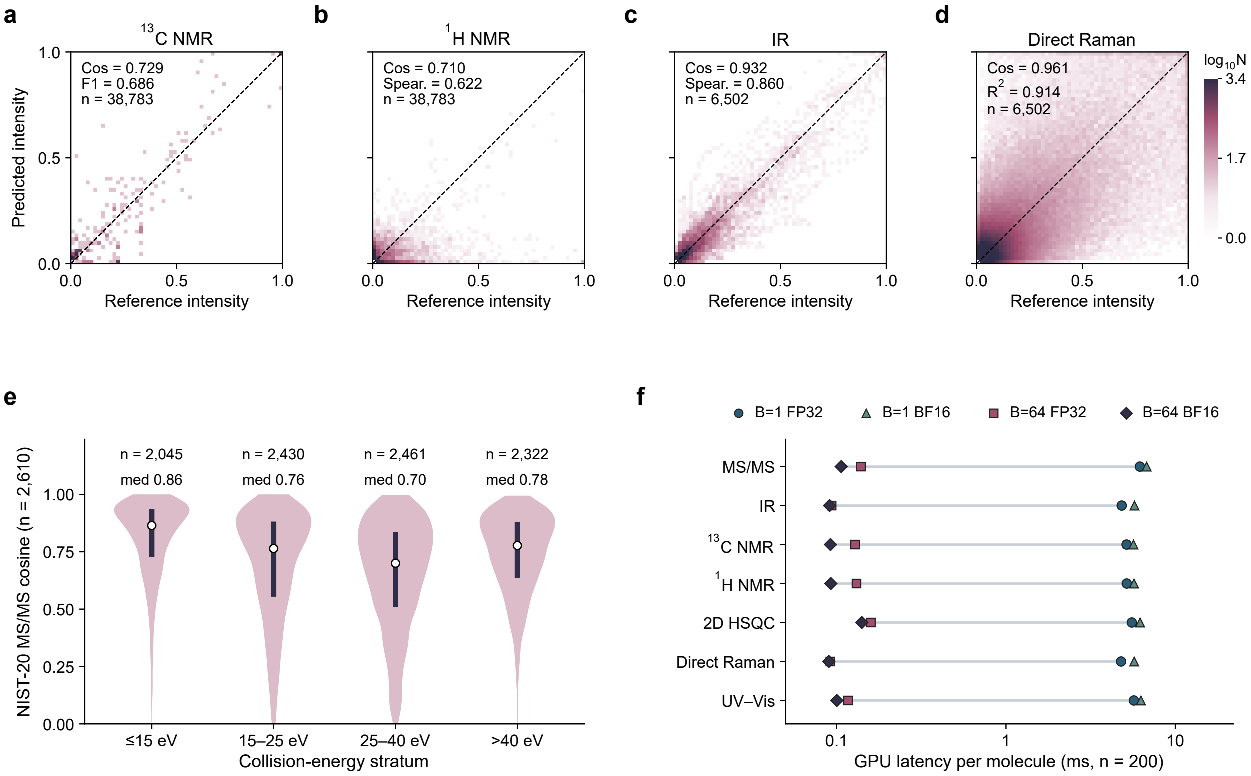


**Supplementary Figure 1 | Forward multi-modality parity distributions, collision-energy MS/MS stratification and GPU latency scaling.** **a–d,** Square 2D density parity plots comparing SpectJEPA predictions against reference targets on held-out splits for $^{13}C$ NMR (a; $n$ = 38,783 SECS molecules), $^{1}H$ NMR (b; $n$ = 38,783 SECS molecules), IR (c; $n$ = 6,502 QM9S molecules) and direct Raman (d; $n$ = 6,502 QM9S molecules). **e,** Molecule-averaged Orbitrap HCD MS/MS cosine similarity stratified across collision-energy regimes on held-out NIST-20 scaffold-split molecules ($n$ = 2,610 molecules, 31,713 spectra; violins and boxes indicate median and interquartile range). **f,** Single-molecule (batch 1) versus batched (batch 64) forward inference latency distributions in FP32 and BF16 precision across $n$ = 200 stratified molecules per modality on an uncontended RTX 5090 GPU (median and IQR).

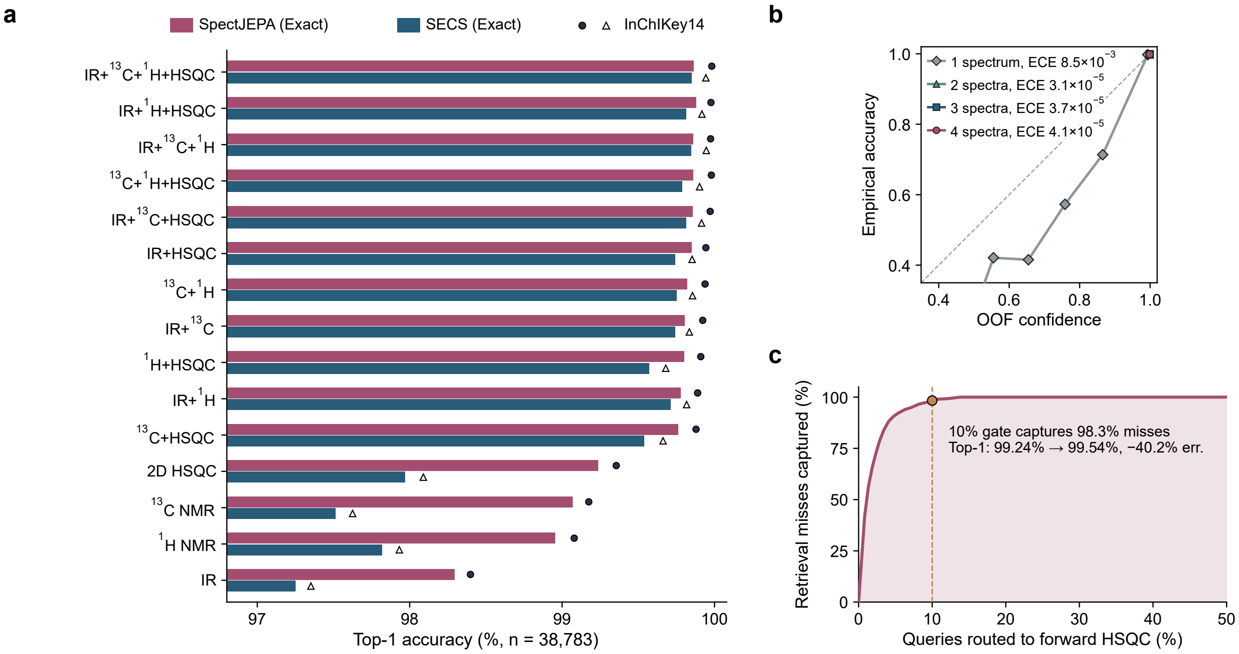



**Supplementary Figure 2 | Complete 15-subset SECS retrieval matrix, multi-cardinality reliability diagrams and margin-gated verification.** **a,** Held-out Top-1 exact-SMILES and InChIKey14 retrieval accuracy across all 15 non-empty single- and multi-spectrum subsets on the unconstrained $38,783 \times 38,783$ SECS benchmark comparing SpectJEPA with protocol-matched SECS baselines ($n$ = 38,783 queries). **b,** Square out-of-fold confidence reliability diagrams across one-, two-, three- and four-spectrum cardinalities ($n$ = 38,783 queries; dashed line, $y = x$). **c,** Cumulative fraction of 2D HSQC Top-1 retrieval misses captured and resulting reranked Top-1 accuracy as a function of the fraction of lowest-margin queries routed to forward 2D HSQC simulation ($n$ = 38,783 queries; vertical dashed line marks the 10% margin gate capturing 98.3% of errors).

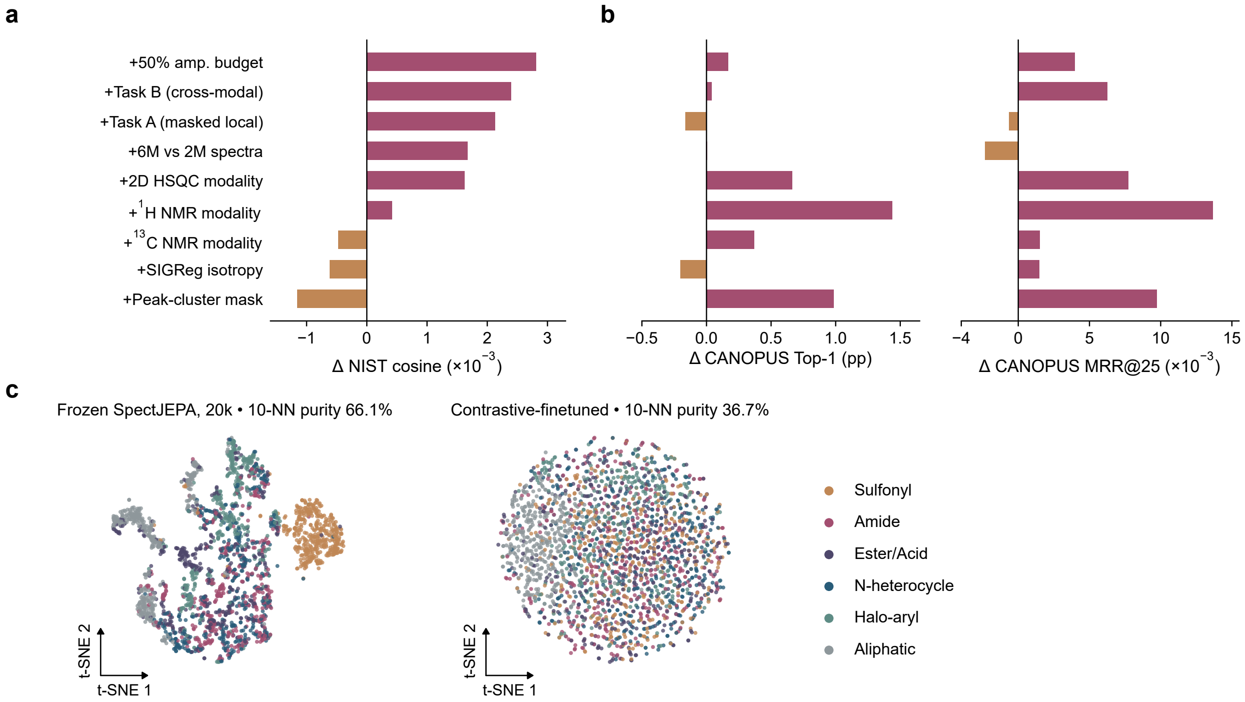


**Supplementary Figure 3 | Unfiltered signed 20,000-step pretraining ablations and contrastive-versus-predictive embedding geometry. a,b,** Complete signed marginal changes at exactly 20,000 pretraining updates across all controlled objective, masking, regularization and NMR-modality ablations on forward NIST-20 MS/MS cosine (a; $\times 10^{-3}$, $n$ = 2,610 molecules) and three-fold blind CANOPUS MS/MS Top-1 accuracy and MRR@25 (b; $n$ = 2,438 queries across 3 folds), transparently displaying both positive target gains and near-zero cross-regime terms. **c,** Frameless square t-SNE manifolds comparing frozen 20,000-step SpectJEPA molecular embeddings (left; 512-D cosine 10-NN superclass purity = 66.1%) against instance-contrastive fine-tuned embeddings (right; 10-NN purity = 36.7%) across $n$ = 2,400 held-out molecules spanning six chemical superclasses.

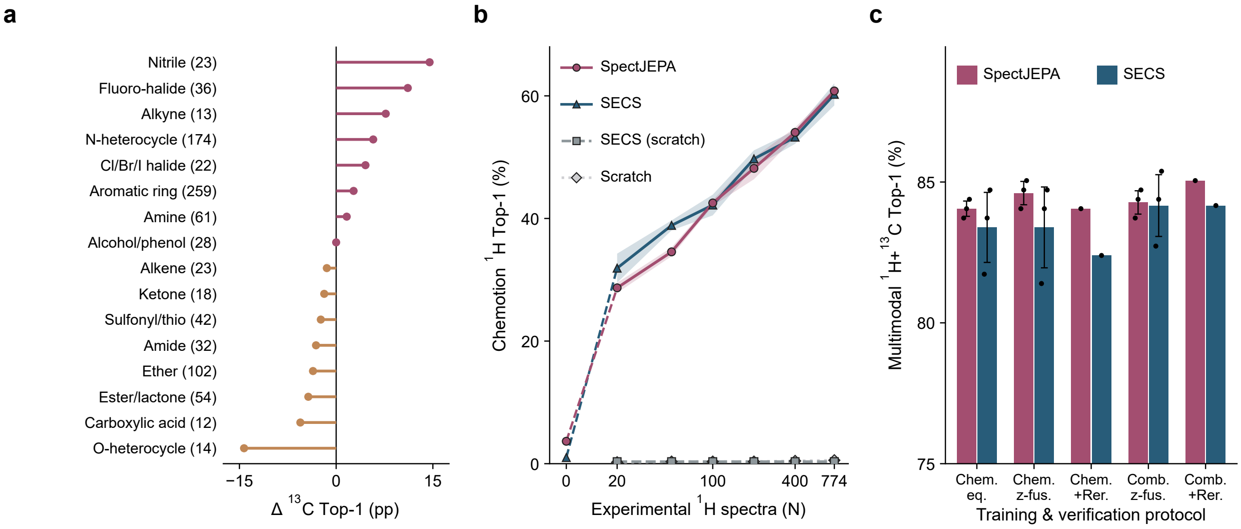


**Supplementary Figure 4 | Complete 16-motif Chemotion NMR breakdown, experimental $^{1}H$ sample efficiency and matched reranking protocols.** **a,** Diverging lollipop comparison of full fine-tuned Chemotion $^{13}C$ NMR Top-1 accuracy differences (SpectJEPA minus SECS, percentage points) across all 16 SMARTS functional-group strata with $n \geq 12$ test molecules (mean across $n = 3$ seeds on the 301-molecule paired test bank). **b,** Experimental Chemotion $^{1}H$ NMR sample-efficiency curve from $N = 0$ to 774 training spectra evaluated on the 301-molecule paired bank (mean $\pm$ s.d. across $n = 3$ seeds). **c,** Protocol-matched comparison of Chemotion-only $^{1}H$+$^{13}C$ fusion ($n = 3$ seeds and seed-42 forward reranking) versus multi-source experimental $^{1}H$ + Chemotion $^{13}C$ fusion with bidirectional forward reranking across $n = 301$ paired test molecules.

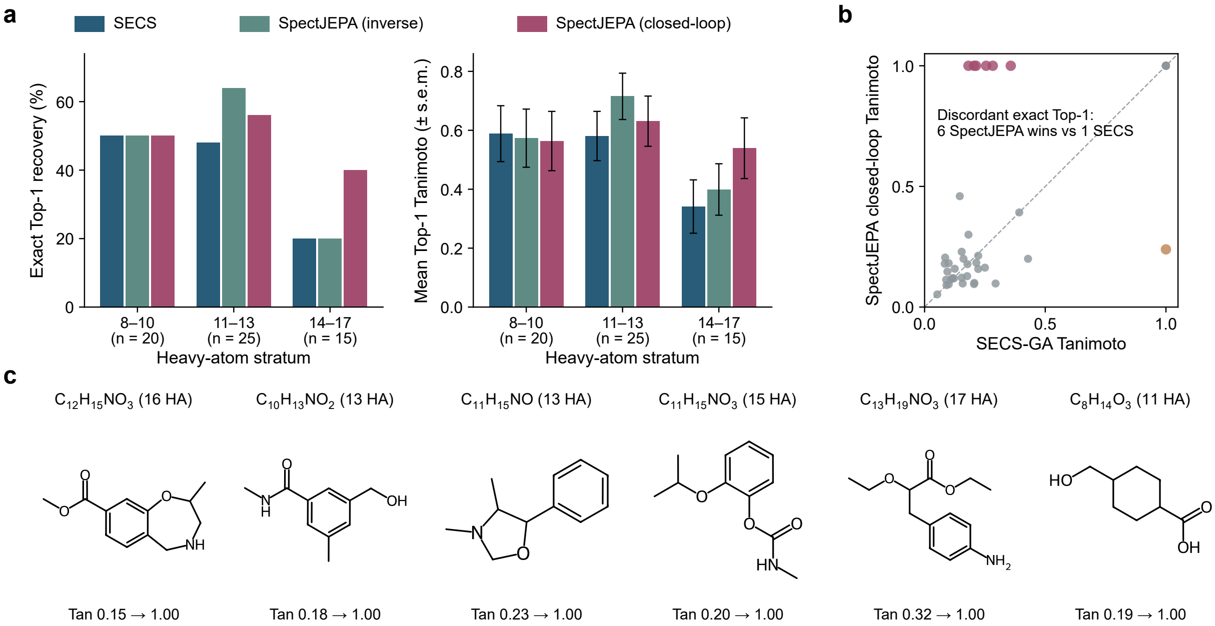


**Supplementary Figure 5 | Heavy-atom stratification, paired per-query Tanimoto analysis and de novo gallery on the 60-query library-free GraphGA benchmark.** **a,** Generation-20 exact 2D topology Top-1 recovery (left) and mean $\pm$ s.e.m. Top-1 structural Tanimoto (right) stratified by molecular size across the $n = 60$ benchmark (8–10, 11–13 and 14–17 heavy atoms; $n = 20$, 25 and 15 unseen test targets, respectively; zero candidate-bank lookup). **b,** Square per-query Generation-20 Top-1 Tanimoto comparison between SpectJEPA closed-loop evolution and unidirectional SECS-GA across all $n = 60$ unseen targets initialized from identical distant seeds (Tanimoto $\leq 0.35$; dashed line, $y = x$; 6 versus 1 discordant exact topological recoveries). **c,** Six representative unseen test molecules reconstructed exactly at rank 1 from distant training seeds by closed-loop SpectJEPA GraphGA evolution in ~3.6 s per query.

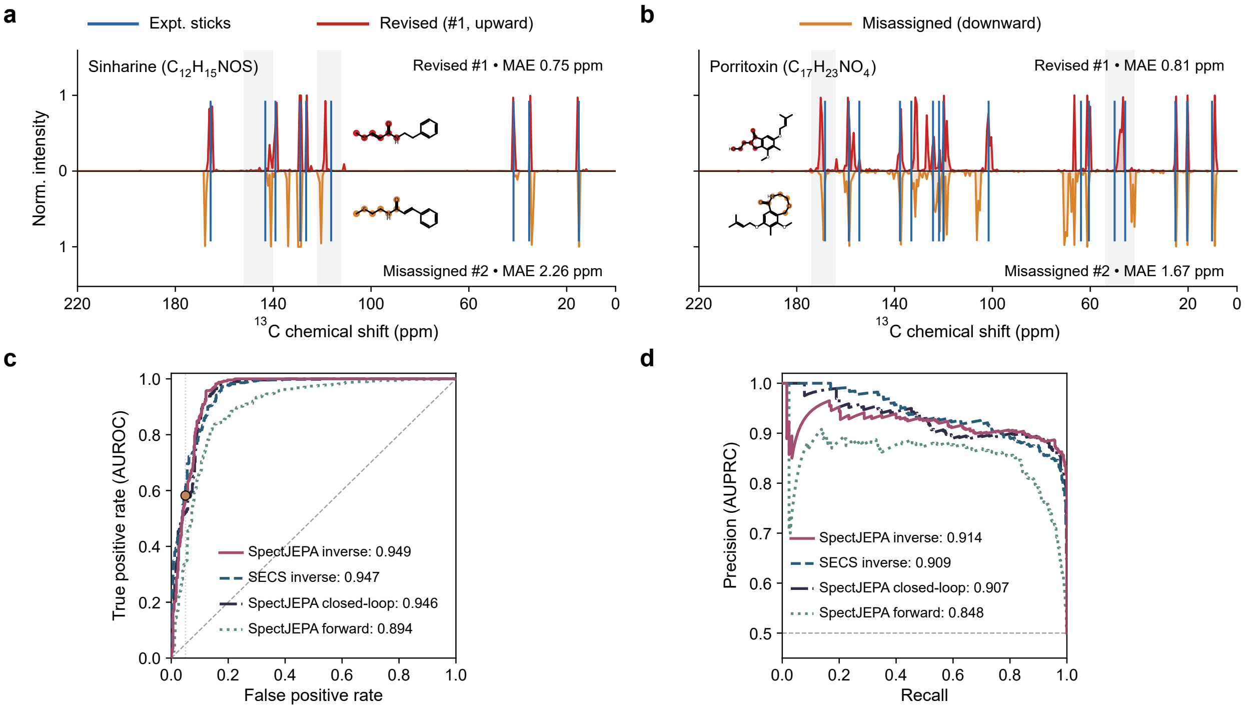



**Supplementary Figure 6 | Mirror $^{13}C$ NMR verification of sinharine and porritoxin and ROC/PR calibration of the Chemotion repository audit.** **a,b,** Experimental literature $^{13}C$ NMR chemical shifts (vertical royal-blue sticks) mirrored against forward SpectJEPA simulated spectra for the total-synthesis-revised structure (upward, crimson; rank #1 in 38,791 bank) and originally misassigned structure (downward, ochre; rank #2) of sinharine (a; $C_{12}H_{15}NOS$, forward Hungarian MAE 0.75 versus 2.26 ppm) and porritoxin (b; $C_{17}H_{23}NO_4$, forward MAE 0.81 versus 1.67 ppm)[6]. **c,d,** Square receiver operating characteristic (c; AUROC = 0.949 inverse, 0.946 bidirectional, 0.894 forward-only) and precision–recall (d; AUPRC = 0.914 inverse) curves for detecting synthetic structure-swapped depositions across $n = 3,332$ public Chemotion $^{13}C$ NMR entries and 500 swap controls.

### 3. Supplementary Tables

**Supplementary Table 1 | Forward spectrum simulation benchmarks across seven analytical modalities, checkpoint provenance and single-molecule RTX 5090 latency.**

| Modality & Protocol | Held-Out Test Scope | SpectJEPA | Matched Comparator / Control |
| --- | --- | --- | --- |
| **Forward spectral prediction accuracy (validation-selected checkpoints)** | | | |
| MS/MS (NIST-20 HCD, 60k val-best) | 31,713 spectra / 2,610 mol | **0.7222** (40k: 0.7203; 20k: 0.7190) | MassFormer: 0.7061; Uni-Mol (no SSL): 0.7183 |
| UV–Vis (QM9S all-H, 8.2k) | 6,502 mol, 240 bins (1.5–13.5 eV) | **0.9473** cos (**0.8693** $R^2$) | Full DetaNet: 0.9291 cos (0.8456 $R^2$) |
| Raman (E(3) Hessian + $\partial\alpha/\partial R$, 8.2k) | 6,502 mol, FP64 normal modes | **100% valid**; med Spear **0.977** | Summary: mean Spear 0.9743; med/mean cos 0.849 / 0.827 |
| Raman (direct head, 8.2k) | 6,502 mol (QM9S) | **0.9606** cos | DetaNet (shared head): 0.9595 cos |
| IR (direct head, 8.2k) | 6,502 mol (QM9S) | **0.9315** cos | Uni-Mol (no SSL control): 0.9310 cos |
| $^{13}$C NMR (512-bin direct, 8.2k) | 38,783 mol (SECS) | **0.7294** cos | DetaNet (shared head): 0.5402 cos |
| $^{1}$H NMR (10,000-pt direct, 8.2k) | 38,783 mol (SECS) | **0.7102** cos | DetaNet (shared head): 0.5502 cos |
| 2D HSQC (512 $\times$ 512 direct, 8.2k) | 38,783 mol (SECS) | **0.8205** cos | DetaNet (shared head): 0.6507 cos |
| **Uncontended NVIDIA RTX 5090 latency ($n$ = 200 stratified molecules per modality, FP32 median [IQR])** | | | |
| MS/MS / IR / UV–Vis | Single-mol ($B$ = 1) FP32 | **6.17 [6.12–6.48] / 4.83 / 5.69 ms** | Batch-64: 0.14 / 0.09 / 0.12 ms/mol |
| $^{13}$C NMR / $^{1}$H NMR / 2D HSQC | Single-mol ($B$ = 1) FP32 | **5.15 / 5.17 / 5.54 ms** | Batch-64: 0.13 / 0.13 / 0.16 ms/mol |
| E(3) Raman eigensynthesis | Neural (75.9 ms) + FP64 eig (3.8 ms) | **79.87 ms** | B3LYP/def2-TZVP: 926.6 s ($1.2 \times 10^4 \times$; $7.2 \times 10^5 \times$ at 30 atoms) |
| All 7 modalities from SMILES | Incl. RDKit MMFF94 (29.9 ms) | **142.34 ms** (neural+eig: 112.4 ms) | QM9 DFT+QCxMS: 3,762.5 s ($\mathbf{2.6} \times \mathbf{10^4} \times$ incl. conf.; $\mathbf{3.3} \times \mathbf{10^4} \times$ neural) |

Bold values mark the best score or fastest runtime within each matched comparison. ’Uni-Mol (no SSL)’ denotes the identical official 3D Uni-Mol backbone fine-tuned directly without SpectJEPA dual-task pretraining.

**Supplementary Table 2 | Unconstrained 38,783 × 38,783 SECS single- and multi-spectrum retrieval, cardinality summaries, isomer strata and five-fold closed-loop reranking.**

| Modality Subset or Stratum | Spectra | SpectJEPA Top-1 (%) | SECS Top-1 (%) | SpectJEPA Top-5 (%) | SpectJEPA MRR@25 | SpectJEPA InChIKey14 (%) |
|---|---|---|---|---|---|---|
| **All 15 non-empty spectral subsets (unconstrained 38,783-candidate bank, FP32)** | | | | | | |
| IR | 1 | **98.2931** | 97.2488 | **99.7112** | **0.989667** | **98.3988** |
| $^{13}C$ NMR | 1 | **99.0666** | 97.5118 | **99.9046** | **0.994586** | **99.1749** |
| $^{1}H$ NMR (standalone / 15-combo) | 1 | **98.9557** / 98.9532 | 97.8186 | **99.9175** | **0.994164** | **99.0795** |
| 2D HSQC (standalone / 15-combo) | 1 | **99.2419** / 99.2368 | 97.9682 | **99.9459** | **0.995782** | **99.3554** |
| IR + $^{13}C$ NMR | 2 | **99.8040** | 99.7422 | **99.9974** | **0.999001** | **99.9226** |
| IR + $^{1}H$ NMR | 2 | **99.7757** | 99.7112 | **99.9923** | **0.998824** | **99.8891** |
| IR + 2D HSQC | 2 | **99.8479** | 99.7422 | **100.0000** | **0.999227** | **99.9433** |
| $^{13}C$ NMR + $^{1}H$ NMR | 2 | **99.8195** | 99.7499 | **99.9923** | **0.999063** | **99.9381** |
| $^{13}C$ NMR + 2D HSQC | 2 | **99.7602** | 99.5359 | **99.9948** | **0.998763** | **99.8788** |
| $^{1}H$ NMR + 2D HSQC | 2 | **99.7989** | 99.5694 | **100.0000** | **0.998961** | **99.9098** |
| IR + $^{13}C$ NMR + $^{1}H$ NMR | 3 | **99.8608** | 99.8453 | **100.0000** | **0.999299** | **99.9742** |
| IR + $^{13}C$ NMR + 2D HSQC | 3 | **99.8556** | 99.8118 | **99.9974** | **0.999268** | **99.9716** |
| IR + $^{1}H$ NMR + 2D HSQC | 3 | **99.8788** | 99.8143 | **100.0000** | **0.999390** | **99.9768** |
| $^{13}C$ NMR + $^{1}H$ NMR + 2D HSQC | 3 | **99.8608** | 99.7860 | **100.0000** | **0.999304** | **99.9794** |
| IR + $^{13}C$ NMR + $^{1}H$ NMR + 2D HSQC | 4 | **99.8633** | 99.8479 | **100.0000** | **0.999317** | **99.9820** |
| **Cardinality summaries (mean ± s.d. across subsets of size $k$)** | | | | | | |
| 1-spectrum mean ± s.d. (4 subsets) | 1 | **98.89 ± 0.36** | 97.64 ± 0.28 | **99.87 ± 0.09** | **0.9935 ± 0.0023** | **99.01 ± 0.36** |
| 2-spectrum mean ± s.d. (6 subsets) | 2 | **99.80 ± 0.03** | 99.68 ± 0.09 | **100.00 ± 0.00** | **0.9990 ± 0.0002** | **99.91 ± 0.02** |
| 3-spectrum mean ± s.d. (4 subsets) | 3 | **99.86 ± 0.01** | 99.81 ± 0.02 | **100.00 ± 0.00** | **0.9993 ± 0.0000** | **99.98 ± 0.00** |
| **Same-formula isomer disambiguation (20,939 non-unique-formula queries in 38,783 bank; 1s → 4s)** | | | | | | |
| Constitutional isomers ($n$ = 18,972) | 1 → 4 | **99.19 → 99.99** | 98.13 → 99.95 | 100.00 (4s) | – | – |
| Positional regioisomers ($n$ = 1,867) | 1 → 4 | **98.35 → 99.89** | 96.56 → 99.79 | 100.00 (4s) | – | – |
| Chiral stereoisomers ($n$ = 100) | 1 → 4 | 53.75 → 54.00 | 52.25 → 61.00 | 100.00 (4s) | – | 100.00 |
| **Five-fold formula-grouped out-of-fold bidirectional forward reranking (Top-20 candidates)** | | | | | | |
| $^{13}C$ NMR + forward $^{13}C$ rerank | 1 | **99.4508** (from 99.0666) | – | 99.9046 | – | −41.2% rel. error |
| $^{1}H$ NMR + forward $^{1}H$ rerank | 1 | **99.5049** (from 98.9532) | – | 99.9175 | – | −52.7% rel. error |
| 2D HSQC (bottom-10% margin gate) | 1 | **99.5436** (from 99.2368) | – | 99.9459 | – | −40.2% rel. error |
| $^{13}C$ + $^{1}H$ NMR + forward rerank | 2 | **99.8659** (from 99.8195) | – | 99.9923 | – | −25.7% rel. error |

Standalone full-matrix FP32 evaluation and 512-row chunked 15-combination GEMM differ by 1–2 exact floating-point ties out of 38,783 queries on $^{1}H$ NMR (98.9557% vs 98.9532%) and 2D HSQC (99.2419% vs 99.2368%), while InChIKey14 connectivity accuracy is identical (99.0795% and 99.3554%).

**Supplementary Table 3 | Complete controlled 20,000-update pretraining ablations (signed forward and inverse marginal effects) and blind corruption stress tests.**

| Ablation or Perturbation Condition | Matched Comparison Basis | $\triangle$NIST MS/MS Cos ($\times 10^{-3}$) | $\triangle$CANOPUS Top-1 (pp) | $\triangle$CANOPUS MRR@25 ($\times 10^{-3}$) |
| --- | --- | --- | --- | --- |
| **Controlled marginal contributions at exactly 20,000 optimizer updates (all signed terms reported)** | | | | |
| +50% visible amplitude budget | Full 6M minus unbudgeted peak mask | **+2.81** | **+0.17** | **+3.97** |
| +Task B (cross-modal regression) | Bimodal AB minus A-only | **+2.40** | **+0.04** | **+6.24** |
| +Task A (intra-modal peak latent) | Full 6M minus B-only | **+2.13** | −0.16 | −0.67 |
| +6-modality scaling (vs bimodal) | Full 6M minus bimodal MS+Mol | **+1.67** | **+0.01** | −2.33 |
| +Peak-cluster vs span masking | Full 6M minus contiguous span mask | −1.15 | **+0.99** | **+9.72** |
| +SIGReg isotropic sketch | Full 6M minus unregularized | −0.62 | −0.20 | **+1.48** |
| +$^{1}H$ NMR pretraining branch | Full 6M minus 5M without $^{1}H$ NMR | **+0.42** | **+1.44** | **+13.68** |
| +2D HSQC pretraining branch | Full 6M minus 5M without 2D HSQC | **+1.62** | **+0.67** | **+7.75** |
| +$^{13}C$ NMR pretraining branch | Full 6M minus 5M without $^{13}C$ NMR | −0.48 | **+0.37** | **+1.53** |
| **Blind spectral corruption stress tests on unconstrained 38,783-candidate SECS bank (Top-1 %)** | | | | |
| $^{13}C$ NMR random peak drop (5 / 10 / 15%) | SpectJEPA (blind) vs SECS | **97.38 / 93.40 / 87.13%** | 92.33 / 83.54 / 72.38% | +5.05 to +14.75 pp |
| $^{13}C$ NMR random peak drop (25 / 35 / 45%) | SpectJEPA (blind) vs SECS | **65.98 / 32.31 / 10.37%** | 46.44 / 19.75 / 5.95% | **+19.54** / +12.56 / +4.42 pp |
| $^{13}C$ NMR contiguous span occlusion (15 / 25%) | SpectJEPA (blind) vs SECS | **75.09 / 49.81%** | 61.99 / 37.24% | +13.10 / +12.57 pp |
| $^{13}C$ NMR $CDCl_3$ excision / unmasked spike | SpectJEPA (blind [mask-aware]) vs SECS | **98.33 / 57.18%** [98.39%] | 94.79 / 30.94% | +3.54 / **+26.24 pp** |
| $^{13}C$ NMR DMSO-$d_6$ / $CD_3OD$ excision | SpectJEPA (blind) vs SECS | **96.15 / 96.60%** | 91.08 / 91.77% | +5.07 / +4.83 pp |
| $^{13}C$ NMR dual-solvent loss + 15% peak drop | SpectJEPA (blind) vs SECS | **76.75%** | 60.10% | **+16.65 pp** |
| IR 64 $cm^{-1}$ span occlusion (5 → 25%) | SpectJEPA (blind) vs SECS | **77.93 → 14.80%** | 77.00 → 13.93% | +0.62 to +1.04 pp |
| IR atmospheric $CO_2$ excision / spike | SpectJEPA (blind) vs SECS | **98.22 / 89.24%** | 97.00 / 86.86% | +1.22 / +2.38 pp |

All 20,000-step ablations share identical initializations and optimization budgets; CANOPUS deltas reflect equal-weighted three-fold test means ($n$ = 2,438 queries).

**Supplementary Table 4 | Zero-overlap experimental Chemotion solution NMR transfer ($n$ = 3 seeds, mean $\pm$ s.d.) and blind CANOPUS (3 folds) and CASMI MS/MS benchmarks.**

| Experimental Benchmark & Protocol | Candidate Pool | SpectJEPA Top-1 (%) | Matched Baseline Top-1 (%) | Secondary Metric (Top-5 or MRR@25) |
| --- | --- | --- | --- | --- |
| **Chemotion experimental NMR transfer ($n$ = 301 paired test queries; mean $\pm$ s.d. across 3 seeds where fine-tuned)** | | | | |
| $^{13}C$ NMR zero-shot (uncleaned raw) | 301 / 3,000 | **57.14 / 35.55** | SECS: 47.18 / 26.58 | Top-5 (301): **77.08** vs 72.43% |
| $^{13}C$ NMR zero-shot (solvent-cleaned) | 301 / 3,000 | 66.78 / **57.48** | SECS: **67.44** / 57.48 | MRR@25 (301): 0.761 vs 0.765 |
| $^{13}C$ NMR physics-aug. simulation ($N$ = 0) | 301 / 3,000 | **69.77 / 60.80** | SECS: 67.11 / 56.81 | +2.66 / +3.99 pp zero-real gain |
| $^{13}C$ NMR few-shot ($N$ = 250 / 500) | 301 / 3,000 | **72.65 / 64.45** | SECS full ($N$ = 1,874): 72.65 / 63.79 | 7.5$\times$ and 3.7$\times$ sample efficiency |
| $^{13}C$ NMR full fine-tune ($N$ = 1,874) | 301 / 3,000 | **75.19 $\pm$ 0.41 / 69.32 $\pm$ 0.41** | SECS: 72.65 $\pm$ 1.64 / 63.79 $\pm$ 0.98 | Scratch (301): 1.33%; SECS-scr: 18.72% |
| $^{1}H$ NMR full fine-tune ($N$ = 774) | 301 / 3,000 | **60.80 $\pm$ 0.47 / 48.06 $\pm$ 0.16** | SECS: 60.24 $\pm$ 1.81 / 48.06 $\pm$ 1.25 | Top-5 (301): 81.40 $\pm$ 0.54% |
| $^{1}H$ + $^{13}C$ equal-weight fusion (Chemotion) | 301 / 3,000 | **84.05 $\pm$ 0.27 / 81.28 $\pm$ 0.31** | SECS: 83.39 $\pm$ 1.24 / 79.07 $\pm$ 1.69 | Top-5 (301): **94.02 $\pm$ 0.27%** |
| $^{1}H$ + $^{13}C$ $z$-score fusion (Chemotion) | 301 / 3,000 | **84.61 $\pm$ 0.41 / 81.84 $\pm$ 0.31** | SECS: 83.39 $\pm$ 1.44 / 79.62 $\pm$ 1.13 | MRR@25 (3,000): **0.858 $\pm$ 0.002** |
| $^{1}H$ + $^{13}C$ + forward rerank (Chemotion, s42) | 301 | **84.05** (from 83.72) | SECS reranked: 82.39 (from 81.73) | MRR@25: **0.8846** vs 0.8792 |
| $^{1}H$ (combined real) + $^{13}C$ + forward rerank (s42) | 301 | **85.05** (from 84.39) | Chemotion SECS reranked: 82.39 | MRR@25: **0.8970** (Top-5: 95.35%) |
| **Blind experimental MS/MS candidate elucidation (CANOPUS 3 folds, $n$ = 2,438; CASMI, $n$ = 500)** | | | | |
| CANOPUS standalone inverse (20k) | 9.22M exact formula | 31.10 $\pm$ 0.92 | DreaMS: **31.17**; Scratch: 22.31 $\pm$ 0.70 | MRR@25: **0.427 $\pm$ 0.006** vs 0.427 |
| CANOPUS + Fwd rerank (unseen-val) | 9.22M exact formula | **32.98 $\pm$ 0.91** | DreaMS: 31.17 (+1.88 pp vs inv.) | MRR@25: **0.443 $\pm$ 0.006** |
| CANOPUS + Fwd rerank (full-val sensitivity) | 9.22M exact formula | **34.58 $\pm$ 0.41** | Top-25 recall ceiling: 75.64 $\pm$ 0.34 | MRR@25: **0.459 $\pm$ 0.001** |
| CASMI in-lib ($n$ = 82) [overall $n$ = 500] | 9.64M (16.4% cov.) | 12.20–17.07 [2.00–2.80] | DreaMS: **18.29** [3.00]; FP: 14.63 [2.40] | Top-25: **42.68%** vs 32.93% [**7.00%** vs 5.40%]; MRR: **0.2306** |

Chemotion-only $^{1}H$+$^{13}C$ fusion trains solely on paired Chemotion spectra (774 $^{1}H$, 1,874 $^{13}C$); 'combined real' adds 1,330 non-overlapping experimental $^{1}H$ spectra during $^{1}H$ fine-tuning.

**Supplementary Table 5 | Library-free GraphGA de novo elucidation, retrospective natural-product structural revisions and Chemotion $^{13}C$ NMR repository audit.**

| Task, Compound or Audit Category | SpectJEPA / Count | Comparator / Share | Primary Metric / Forward MAE | Secondary Metric / Details |
| --- | --- | --- | --- | --- |
| **Library-free GraphGA de novo elucidation (zero bank lookup, seed Tanimoto $\leq$ 0.35, 20 generations)** | | | | |
| SpectJEPA (closed-loop, $n = 60$) | **50.00%** Top-1 | SECS (inverse): 41.67% | **40.0% vs 20.0%** (14–17 HA) | Mean Tan 0.586; med **3.58 s**/query |
| SpectJEPA (inverse, $n = 60$) | 48.33% Top-1 | SECS (inverse): 41.67% | 48.33% Top-5 (+6.67 pp) | Mean Tan **0.589**; Best-5 Tan **0.616** |
| Expanded SECS sweep ($n = 240$) | **55.83 / 56.67%** (bi / inv) | SECS (inverse): 48.33% | **56.25 / 57.50%** Top-5 (+7.50 / +8.34 pp) | Mean Tan **0.649 / 0.652** vs 0.604 |
| Zero-shot Chemotion expt. $^{13}C$ ($n = 64$) | **14.06 / 15.62%** (bi / inv) | SECS (inverse): 10.94% | $\leq$13 HA: **28.6–35.7%** vs 14.3% | Exact 17-HA $C_{14}H_{11}FN_2$ & 15-HA $C_{13}H_{10}N_2$ |
| **Retrospective revision of misassigned natural products (unconstrained 38,791-candidate $^{13}C$ NMR bank & forward MAE, ppm)** | | | | |
| Isoeugenetin methyl ether ($C_{13}H_{14}O_4$) | **Rank 1** (0.957) | Orig. Rank 75 (0.415) | **0.60** vs 3.40 ppm | Soft cos: **0.770** vs 0.370 |
| Sinharine ($C_{12}H_{15}NOS$) | **Rank 1** (0.950) | Orig. Rank 2 (0.752) | **0.75** vs 2.26 ppm | Soft cos: **0.826** vs 0.498 |
| Porritoxin ($C_{17}H_{23}NO_4$) | **Rank 1** (0.901) | Orig. Rank 2 (0.667) | **0.81** vs 1.67 ppm | Soft cos: **0.703** vs 0.573 |
| Annuionone A ($C_{13}H_{20}O_3$) | **Rank 1** (0.928) | Orig. Rank 5 (0.639) | **1.72** vs 4.95 ppm | Soft cos: **0.740** vs 0.666 |
| **Prospective Chemotion $^{13}C$ NMR repository audit ($n$ = 3,332 records across 41,568-structure bank; inverse swap AUROC = 0.9491)** | | | | |
| Consistent records | 2,136 | 64.1% | Inv. med 0.668 | Fwd soft-cos med 0.691 |
| Out-of-domain elemental composition | 365 | 11.0% | Excluded elements | Outside 3D organic domain |
| Moderate spectral discordance | 289 | 8.7% | Partial shift offset | Retained as borderline |
| High-confidence organic anomalies | 263 | 7.9% | Flagged in Supp. Data 1 | 175 swap-rescued, 56 FG, 19 peak/other, 7 flipped, 6 $^{1}H$-in-$^{13}C$ |
| 2D conformer fallbacks | 145 | 4.4% | No 3D embedding | 2D fallback only |
| Acquisition artifacts | 134 | 4.0% | Flagged in Supp. Data 1 | 64 blank solvent, 61 noise, 9 empty |

All 397 high-confidence organic anomaly ($n = 263$) and acquisition-artifact ($n = 134$) records are catalogued in Supplementary Data 1.

### 4. Additional Supplementary Files

Multi-worksheet, ’Contents’-indexed Excel workbooks accompany this manuscript as Supplementary Data:

- **Supplementary Data 1**: Minimalist multi-sheet Excel workbook (Supplementary_Data_1.xlsx) indexing all 397 high-confidence organic anomalies ($n = 263$; including 7 inverted chemical-shift axes, 6 $^{1}H$-in-$^{13}C$ nucleus mislabellings, 56 functional-group contradictions and 175 swap-rescued entries) and acquisition artifacts ($n = 134$; including 64 blank solvent acquisitions, 61 noise-overflow runs and 9 empty/low-SNR records) identified across 3,332 public Chemotion $^{13}C$ NMR records. Columns include Record ID, Chemotion Partition, Audit Category, Diagnostic Subtype, Molecular Formula, Connectivity Hash (InChIKey14), Deposited Canonical SMILES, Carbon Count, Expected Unique Carbons, Raw Peak Count, Solvent-Cleaned Peak Count, Solvent-Only Flag, Inverse Self-Cosine, Inverse Rank (41,568 Bank), Forward $^{13}C$ Soft-Cosine, Forward $^{13}C$ Peak F1 (2-bin), Axis-Reversed Inverse Cosine, Axis-Reversed Inverse Rank, Matched $^{1}H$ Peak Fraction, Bidirectional Anomaly Score, Functional-Group Contradictions, Top-1 Alternative Connectivity Hash, Top-1 Alternative SMILES, and Chemotion Publication ID.
